# A causal spatiotemporal atlas of speech production

**DOI:** 10.64898/2026.12.20.774397

**Authors:** Jianxun Ren, Yafei Zhu, Weigang Cui, Feng Wang, Ying Zhu, Wei Zhang, Evan M. Gordon, Dantong Liu, Yang Long, Xiaoxuan Fu, Gabriel N. Friedman, Philip Cho, Ning Guo, Ruiqi Wang, Shenshen Li, Liang Li, Jiayi Zhu, Jianting Huang, Danhong Wang, Yuanxiang Lin, Nico U.F. Dosenbach, Hesheng Liu

## Abstract

To produce speech, the brain coordinates multiple functional networks to turn a linguistic message into precisely-timed respiratory, laryngeal and orofacial movements^1–6^. Yet, a functional atlas integrating the spatial organization, temporal cascade and causal roles of speech networks, critical for preserving and restoring speech, remains lacking. Here, we developed precision causal spatiotemporal mapping (C-STiM), which combines precision fMRI (*n* = 12; 387.3–509.3 min of rest and task fMRI per participant), electrocorticography (ECoG, *n* = 118 participants, 3,802 electrodes), and direct electrical stimulation (DES; *n* = 13; 60 sites and 1,205 trials) within the same individualized functional network frame, to define the human speech atlas. We found that speech production recruited distinct circuits for linguistic content and speech, spanning five juxtaposed networks. Of these, the language network (LANG) supports linguistic content processing, the action-mode network (AMN) speech motor sequencing, the somato-cognitive action network (SCAN) breathing coordination, and the larynx and face networks phonation and articulation. Disruption of these networks produced anomia, apraxia of speech, dyspnea, and dysarthria^7^, respectively. Temporally, ECoG revealed a cascade from the LANG to the AMN and then to the SCAN, face and larynx networks. Spatially, the LANG, AMN and SCAN formed an anterior-posterior pathway in each of the superior, middle and inferior frontal gyri, an organization also present in the marmoset. This suggests that speech emerged in humans by specializing and repurposing a network scaffold already present in non-human primates. We provide a spatiotemporal causal atlas of speech production that can guide speech-preserving neurosurgery, network-targeted neuromodulation and speech brain-computer interfaces.

## Main Text

Speech, unlike written language, is present in every human society and provides the communicative foundation for complex civilization. It is so fundamental to the human experience that its preservation often takes precedence over removal of a brain tumor or seizure focus^8,9^. Few human skills are as effortless, yet are as demanding, as speaking. Adult speakers retrieve two to three words per second from a mental lexicon of tens of thousands of entries, with about one error per thousand words^3,10^. These words are arranged into syllable sequences in which upcoming sounds already shape the current movement^11^, and the sequences are executed by more than one hundred respiratory, laryngeal and orofacial muscles^12^. Even breathing is reorganized for speech, as speakers inhale more deeply before longer utterances^4,5^. All of this unfolds within about 600 ms for a single word^13,14^. Generating linguistic content, sequencing speech movements and coordinating breathing, phonation and articulation on this timescale require multiple functional units of the brain, recruited in the right order and timed with millisecond precision.

Previous studies of speech production used intracranial stimulation and recordings, as well as lesion mapping, but had to reference their temporal and causal evidence to anatomical regions and group atlas coordinates^1,15–17^. This body of important research revealed that in the medial superior frontal gyrus (SFG), the supplementary motor area (SMA) and pre-SMA are among the earliest cortical regions active before speech^18^ and linked them to word selection^19^, syllable sequencing^20^, speech initiation^18,21,22^, and inhibition^23^. A single cortical region at the junction of the posterior middle frontal gyrus (MFG) and middle precentral gyrus (mPrCG) has been associated with language processing^24^, speech planning and sequencing^1,2,25^, and respiratory and laryngeal control^26,27^. Broca’s area in the inferior frontal gyrus (IFG), seems to be important for language processing^28^ and generating the articulatory sequence before speech onset^15,29^. Stimulation of its posterior part arrested speech frequently in some studies, but rarely in others^16,17,30^.

Recently, precision functional mapping (PFM) studies have shown that the brain consists of intrinsic functional networks that interdigitate at the millimeter scale, vary across individuals and are blurred by group averaging^31–34^. This realization provides a likely explanation for the seeming cross-study inconsistencies, and colocalization of multiple diverse speech functions to the same atlas coordinates. Networks, not anatomical regions, constitute the brain’s functional units^35,36^, and inter-individual variability in their topography^31,33,37–39^ means that identical atlas coordinates can sample distinct networks across individuals. The MFG/mPrCG, for instance, lies at the junction of the LANG, SCAN, AMN, face and dorsal larynx network (Extended Data Fig. 1)^40–42^, so one anatomical region contains patches from five different functional networks.

To safeguard speech during neurosurgery and restore it through neuromodulation and brain-computer interfaces (BCI) if damaged, we therefore need a spatiotemporal causal atlas specifying the networks involved, their precise spatial organization, the temporal order of their engagement and the specific functions they causally determine. Despite its great utility, such an atlas has previously not been generated, because it requires that functional networks be precisely mapped with prolonged MRI scanning in an individual before they undergo brain surgery that includes electrophysiological recording and stimulation.

Here, we introduce precision causal spatiotemporal mapping (C-STiM), which uses each individual’s functional networks, rather than anatomical regions, as the reference frame for aligning temporal and causal data. We identified individualized speech production networks with PFM (*n* = 12; 300 min of rsfMRI and 87.3–209.3 min of task-evoked fMRI per participant), resolved their temporal order with large-scale ECoG recordings (*n* = 118 participants, 3,802 electrodes), and examined the functional role of each network with causal evidence from direct electrical stimulation (DES; *n* = 13 participants, 60 sites and 1,205 trials in total) and robust lesion network mapping (rLNM)^43^ in 28 patients with apraxia of speech, a disorder of speech motor planning.

### Distinct circuits for linguistic content and speech motor processing

To identify the functional networks engaged in human speech production at the individual level, we designed a factorial fMRI localizer task crossing linguistic content (sentences vs. non-words) with production mode (overt vs. covert reading) (*n* = 12, 48.6 minutes per participant, Extended Data Fig. 2a–c). The overall speech-production contrast (overt sentence reading > covert non-words reading) revealed widespread cortical activation across the frontal, temporal and sensorimotor cortices and anterior insula (Fig. 1a and Supplementary Fig. 1; see Extended Data Fig. 2d for group-level results). These activations were significant in five spatially adjacent functional networks identified by PFM (300-minute rsfMRI data per participant, Fig. 1b, see Methods and Supplementary Fig. 2 for all networks), namely the LANG, AMN, SCAN, larynx network and face network (Wilcoxon signed-rank tests; all *P* < 0.001, false discovery rate (FDR) correction). As expected, the auditory network was also activated (Supplementary Fig. 3), reflecting sensory feedback from self-generated speech^44,45^, and was thus excluded from subsequent production-focused analyses (see Methods).

**Fig. 1.**
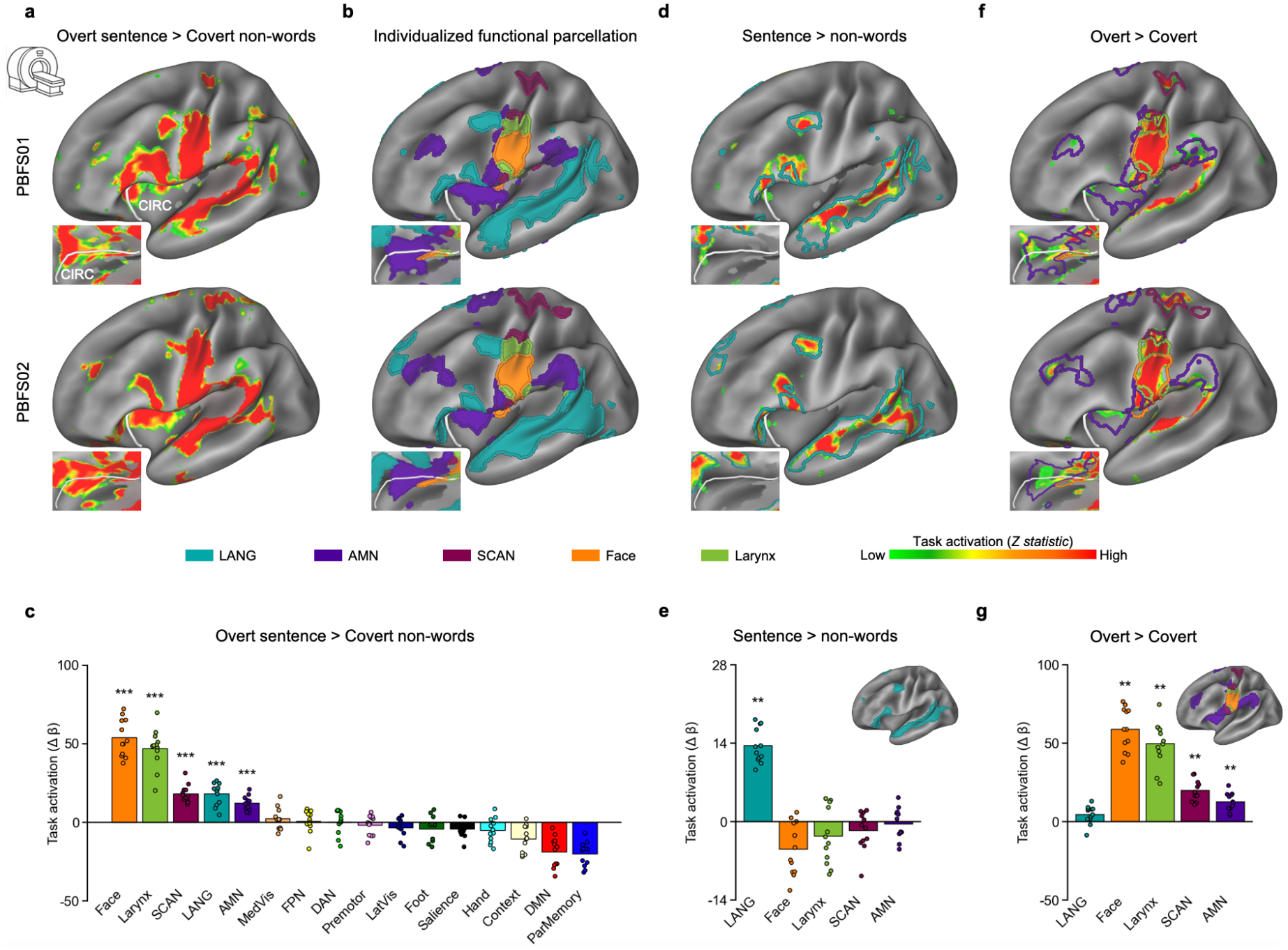
Linguistic content and speech motor circuits in speech production. **a**, Individual-level cortical activation pattern for the overall speech production contrast (overt sentence reading > covert non-words reading) in two representative participants (PBFS01 and PBFS02; see whole-cortex maps in Supplementary Fig. 1). Insets show the anterior insula, which lies deep within the lateral sulcus and is largely hidden in the lateral view. The white line indicates the circular sulcus of the insula (CIRC). **b,** Individualized cortical network parcellations derived from PFM using 300 min of rsfMRI per participant. Highlighted networks include the LANG (cyan), AMN (purple), SCAN (maroon), face (orange) and larynx (green) networks. **c,** Speech-production task activations within individualized functional networks across 12 participants. Significant positive activation was observed only in the face, larynx, SCAN, LANG and AMN networks (Wilcoxon signed-rank tests against zero; all *P* < 0.001, FDR-corrected). Circles represent individual participants. **d,** Cortical activation maps for the speech content contrast (sentences > non-words), with individualized LANG boundaries overlaid, in the two participants. **e,** Linguistic content activation in the five individualized speech-production networks across 12 participants, showing significant positive activation only in the LANG (*P* < 0.01, FDR-corrected). **f,** Cortical activation maps for the speech motor processing contrast (overt > covert reading), with individualized AMN, SCAN, larynx and face network boundaries overlaid, in the two participants. **g,** Speech motor activation within the individualized functional networks across 12 participants, showing significant activation in the AMN, SCAN, larynx and face networks (all *P* < 0.01, FDR-corrected). Activation maps in **a**, **d** and **f** are displayed using network-area-matched thresholds (Supplementary Table 1; see Methods). *** *P* < 0.001, ** *P* < 0.01. FDR, false discovery rate.

We next decomposed these activations into two distinct components, i.e., linguistic content (sentences > non-words) and speech motor (overt > covert reading) processing. In the left hemisphere, the linguistic content processing was selectively localized to the individualized LANG (Fig. 1d,e, and Supplementary Fig. 1; see Extended Data Fig. 2d for group-level results; one-sided Wilcoxon signed-rank test, *P* < 0.01 for LANG; all *P* > 0.133 for other networks, FDR-corrected). To causally examine the role of LANG in linguistic content processing, we performed intracranial DES during picture naming in two participants with stimulation sites within their individualized LANG (Extended Data Fig. 3a,b). Stimulation induced anomia in 14 of 18 and 14 of 17 stimulation trials for these two participants, respectively, without causing complete speech arrest, whereas no naming errors were observed during stimulation-OFF trials (two-sided Fisher’s exact test, *P* < 0.001 for both participants; Extended Data Fig. 3c). Participants named each picture within a carrier phrase (“This is a …”). During stimulation, they continued to produce the carrier phrase but were unable to produce the name, and the articulatory quality of the carrier phrase did not deteriorate (one-sided Wilcoxon signed-rank tests, FDR-adjusted *P* = 1.000 and 0.563 for the two participants, respectively; see Methods, Supplementary Video 1), indicating a selective disruption of target word retrieval rather than speech motor processing.

In contrast to linguistic content processing, speech motor processing preferentially engaged a circuit including the AMN, SCAN, face and larynx networks (Fig. 1f,g and Supplementary Fig. 1; see Extended Data Fig. 2d for group-level results; one-sided Wilcoxon signed-rank tests, all *P* < 0.01, FDR-corrected) rather than the LANG (*P* = 0.073, FDR-corrected). To further support this circuit’s role in speech motor processing, we analyzed focal lesions that caused apraxia of speech (*n* = 28; see Methods) using a recently developed technology termed rLNM^43^. The resulting lesion network showed significant spatial similarity to the speech-motor activation pattern (Pearson’s *r* = 0.54, spin-test *P* = 0.0002; Extended Data Fig. 4) but not the linguistic-content activation pattern (*r* = -0.03, spin-test *P* = 0.437). Together, these results revealed two juxtaposed but functionally distinct circuits: one for linguistic content and one for speech motor processing.

### Temporal cascade of speech production

We collected a large-scale intracranial ECoG dataset^46,47^ to resolve the temporal organization of speech-production networks during an auditory naming task (Fig. 2a and Supplementary Fig. 4; see Methods). In 118 participants, 3,802 electrodes were recorded in the left hemisphere, of which 1,169 electrodes were located within the five targeted speech-production networks. Given the spatial contiguity of the face and larynx networks and sparse larynx-network coverage, their recording sites were pooled into a face/larynx network here. Of the 1,169 sites, a total of 563 electrodes (48.16%; LANG: 196; AMN: 128; SCAN: 43; face/larynx: 196; Fig. 2b) were responsive and included in subsequent analyses.

**Fig. 2.**
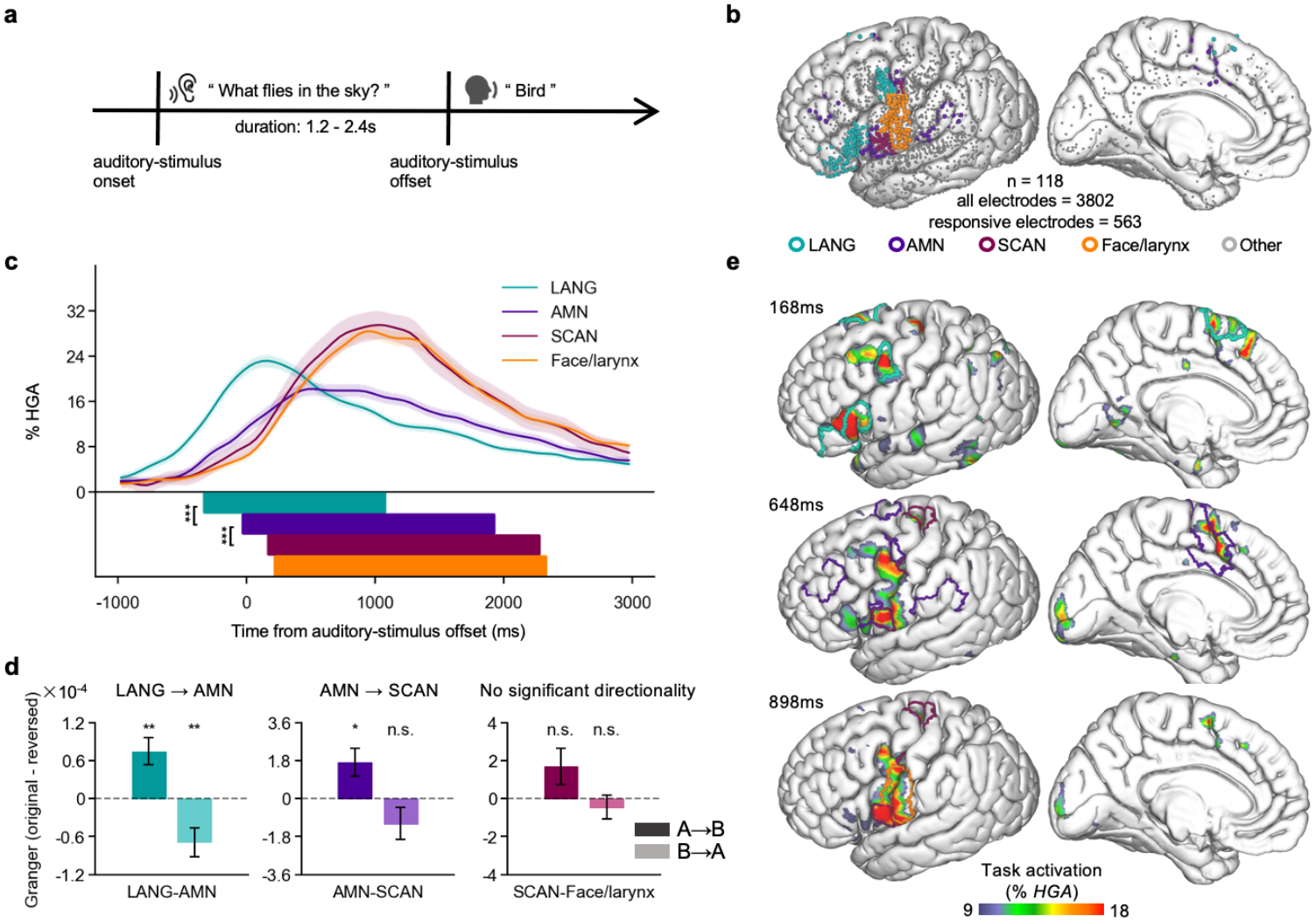
Temporal dynamics across the speech-production networks during an auditory naming task. **a**, Auditory naming task design. Participants listened to a question lasting 1.2–2.4 s and then produced an overt one- or two-word response. **b,** ECoG electrode coverage. After quality control, 3,802 left-hemisphere electrodes from 118 participants were retained, including 563 task-responsive electrodes within the LANG, AMN, SCAN and face/larynx networks. Electrode colors indicate network assignments. Grey denotes non-responsive electrodes and electrodes outside the target networks. **c**, High-gamma activity (HGA) in the target networks, aggregated using hierarchical bootstrap resampling across participants and electrodes within each network. Time zero denotes auditory-stimulus offset. Shaded areas indicate standard errors across all responsive electrodes within each ROI. Colored horizontal bars at the bottom indicate periods of significant activation above baseline. The left edge of each bar marks the onset latency of the corresponding HGA response. Pairwise comparisons of response onset latencies showed that LANG activity preceded AMN activity and AMN activity preceded SCAN activity (permutation tests, both *P* < 0.001). Onset latencies did not differ significantly between SCAN and the pooled face/larynx networks (*P* = 0.53). **d**, Directed interactions between networks, estimated using frequency-domain time-reversed Granger causality in the 70–110 Hz band. Significant directed interactions were observed from LANG to AMN and from AMN to SCAN, but not between SCAN and the pooled face/larynx networks (one-sample t-tests, *P* = 0.028, 0.036, and 0.23, respectively, FDR-corrected). → denotes significant directed interaction. \**P* < 0.05; \*\**P* < 0.01, \*\*\**P* < 0.001; n.s., not significant. **e**, Cortical maps of task-related HGA at representative time points (168, 648, and 898 ms after auditory-stimulus offset). Activation magnitude is expressed as the percentage change in HGA from baseline, and outlines indicate functional network boundaries.

To characterize the network-level temporal profiles, high-gamma activity (HGA) was first averaged across trials within each recording electrode and then aggregated using hierarchical bootstrap resampling across participants and electrodes (see Methods). Relative to auditory-stimulus offset, significant median HGA response onset occurred at −325 ms (95% CI, [-425, -225]) in the LANG and −25 ms (95% CI, [-275, 225]) in the AMN, followed by the SCAN at 175 ms (95% CI, [-25, 325]) and the face/larynx networks at 225 ms (95% CI, [125, 325]) (Fig. 2c). Pairwise latency analysis showed that LANG activity preceded AMN activity (Supplementary Fig. 4c; permutation test, *P* < 0.001) and that AMN activity preceded SCAN activity (*P* < 0.001). Onset latency did not differ between the SCAN and face/larynx networks (*P* = 0.53). To test whether activity onset differs more between patches within the same anatomical region than within the same network, we subdivided the LANG, AMN and SCAN into anatomically defined patches and estimated activity onset separately for each patch (Extended Data Fig. 5a,b and Supplementary Table 2)^48^. Although activity onset varied across patches, the absolute onset-latency differences were greater between patches within the same anatomical region (median, 394.44 ms; 95% CI, 244.44–583.33 ms) than between patches within the same network (median, 200.00 ms; 95% CI, 72.22–405.56 ms; two-sided permutation test, *P* < 0.001; Extended Data Fig. 5c), indicating that the temporal cascade is organized more by network than by anatomical region.

Sequential activity onsets alone cannot differentiate whether the networks interact along this temporal order in series, or are activated independently at different latencies. To differentiate between these two possibilities, we used time-reversal-corrected Granger analysis, which determines whether the past activity of one network improves the prediction of another network’s future activity. Directed interactions from the LANG to the AMN (one-sample t-test, *t(34) = 2.75, P = 0.028*, FDR-corrected; Fig. 2d), and from the AMN to the SCAN (*t*(16) = 2.64, *P* = 0.036, FDR-corrected) were identified. No significant directed interaction was detected between the SCAN and face/larynx networks (*t*(17) = 1.48, *P* = 0.23, FDR-corrected; Fig. 2d), suggesting that neither network consistently led the other, in line with their indistinguishable onset latencies. Cortical HGA maps further illustrated this spatiotemporal progression, with activity concentrated in the LANG at 168 ms, the AMN at 648 ms and the sensorimotor cortex at 898 ms after auditory-stimulus offset (Fig. 2e and Supplementary Video 2). Together, the latency and Granger analyses revealed a temporal cascade from the LANG through the AMN to the SCAN and face/larynx networks during speech production.

### The AMN in speech motor sequencing

With an intermediate response latency between the LANG and sensorimotor cortex, the AMN is likely positioned to bridge speech content processing and motor execution. Its established role in forming and translating action plans into goal-directed movements^42^ suggests that, during speech production, the AMN may sequence linguistically specified content into articulatory motor plans for downstream effector networks. To test this hypothesis, we first designed an fMRI syllable-sequence task with varied speech motor sequencing demands (Extended Data Fig. 6a). Simple and complex sequences were matched for syllable inventory and utterance length but differed in sequential structure: simple sequences repeated the same syllable (e.g., /ga-ga-ga/), whereas complex sequences required successive transitions among different syllables (e.g., /ta-da-ga/). Densely sampled task-fMRI data were collected in two participants (PBFS01: 20 runs, 122 min; PBFS03: 16 runs, 97.6 min). In both participants, the complex > simple contrast selectively showed significant effects in the individualized AMN (Fig. 3a,b and Extended Data Fig. 6b,c; Wilcoxon signed-rank tests, both *P* < 0.017, FDR-corrected; Supplementary Fig. 5), whereas no significant effects were detected in the LANG, SCAN, face or larynx networks (all *P* > 0.066, FDR-corrected).

**Fig. 3.**
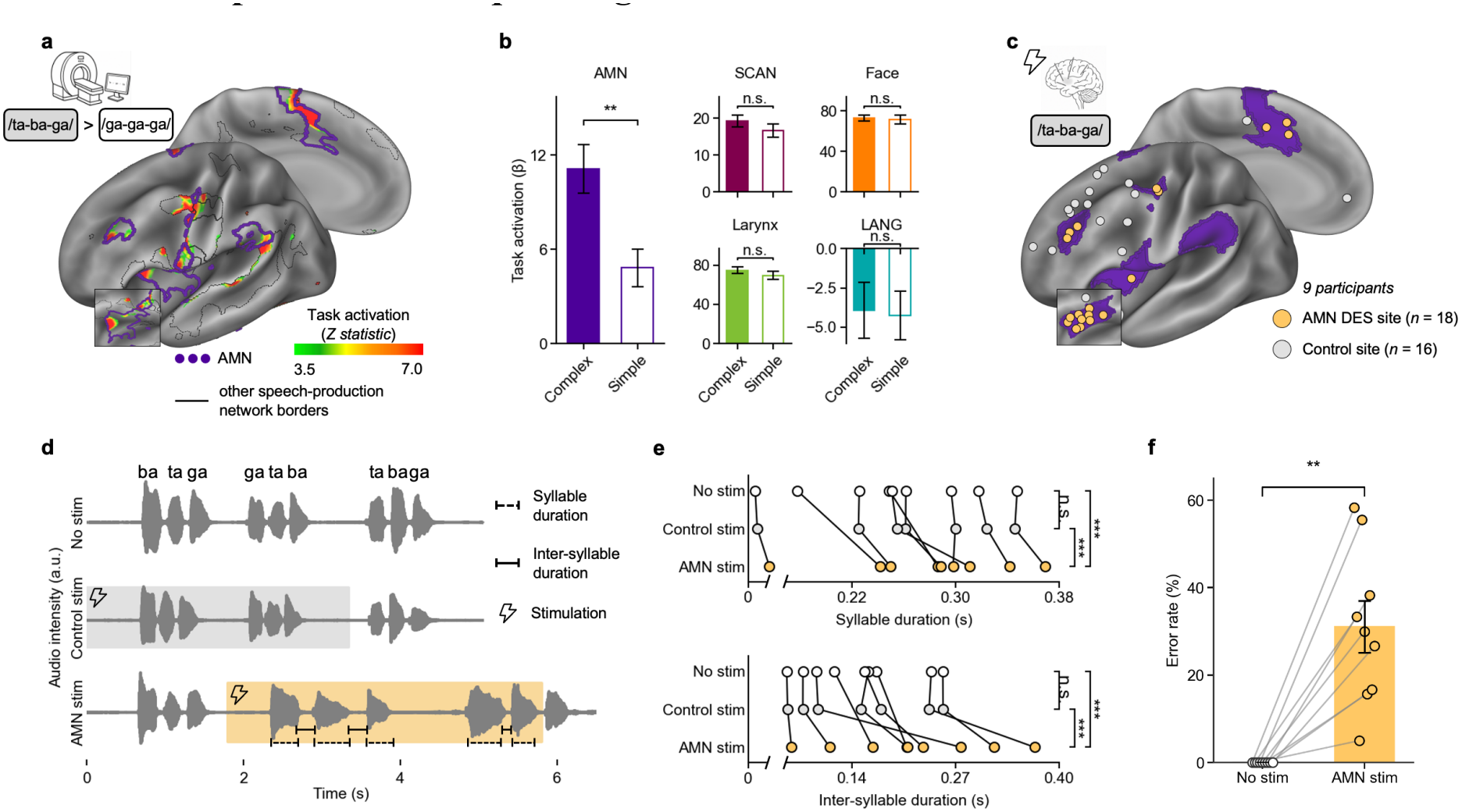
AMN activation and stimulation during speech motor sequencing. **a**, Individual-level task activation for the complex > simple syllable-sequence production contrast in a representative participant (PBFS01), restricted to the individual speech-circuit mask. Purple outlines indicate AMN boundaries; black outlines indicate the other speech-production networks (LANG, SCAN, face, and larynx networks). **b**, Task activations during complex and simple syllable-sequence production within individualized networks in PBFS01. Bars represent the activation effects of complex and simple syllable-sequence production within each individualized network of this participant. Error bars indicate the standard error of the mean (s.e.m.) across runs. Activation was greater for complex than for simple sequences in the AMN (Wilcoxon signed-rank tests, *P* = 0.004, FDR-corrected), with no significant differences in the LANG, SCAN, face or larynx networks (all *P* > 0.066, FDR-corrected). **c**, Locations of stimulation sites within the AMN (*n* = 18; orange) and adjacent control regions (*n* = 16; grey) across nine participants. For visualization, stimulation sites were mapped to group-level networks using network topography–based projection (see Methods). The AMN is shown in purple. **d**, Representative audio waveforms from one participant (DES03) during complex syllable-sequence production under no-stimulation (top), control-site stimulation (middle) and AMN stimulation (bottom) conditions. Grey and yellow shading indicate stimulation periods at control and AMN sites, respectively; lightning symbols mark stimulation onset. **e**, Participant-level syllable durations (top) and inter-syllable durations (bottom) across the three conditions. Each line represents a participant. Both durations were longer during AMN stimulation than during either no stimulation or control-site stimulation (LME models, two-sided post hoc Satterthwaite *t*-tests, ***FDR-adjusted *P* < 0.001 for both AMN contrasts in each panel). n.s., not significant. **f,** Speech error rates during complex syllable-sequence production under no-stimulation and AMN-stimulation conditions. Errors comprise speech distortions, stuttering and pauses. Bars show the mean across nine participants. Paired points and connecting lines represent individual participants. \*\**P* < 0.01, two-sided exact Wilcoxon signed-rank test.

We next used intracranial DES to causally test the AMN’s role in speech motor sequencing. DES was delivered at electrode sites (Fig. 3c) spanning the individualized AMN (*n* = 18) and adjacent control regions (*n* = 16) outside of the AMN during production of complex syllable sequences across nine patients (Supplementary Fig. 6). AMN stimulation slowed sequence production, whereas control-site stimulation did not (Fig. 3d,e and Supplementary Video 3). Stimulation condition (no stimulation, control-site stimulation or AMN stimulation) affected both syllable duration (LME model, main effect, Satterthwaite *F*(2, 83.6) = 34.47, *P* = 1.2 × 10⁻^11^) and inter-syllable duration (*F*(2, 19.2) = 24.67, *P* = 4.9 × 10⁻^6^). Post-hoc comparisons showed that, relative to no stimulation, AMN stimulation prolonged both syllables (AMN stimulation, 0.283 ± 0.021 s; no stimulation, 0.252 ± 0.021 s; mean ± s.e.m.; Satterthwaite *t*(54.5) = 7.91, FDR-corrected *P* = 3.9 × 10⁻^10^) and inter-syllable intervals (AMN stimulation, 0.217 ± 0.032 s; no stimulation, 0.148 ± 0.023 s; *t*(14.2) = 6.42, FDR-corrected *P* = 2.3 × 10⁻^5^), whereas control-site stimulation changed neither significantly (syllable, *t*(100.2) = 1.02, FDR-corrected *P* = 0.31; inter-syllable, *t*(20.6) = 0.09, FDR-corrected *P* = 0.93). Both durations were also longer during AMN than during control-site stimulation (syllable, *t*(157.5) = 5.45, FDR-corrected *P* = 2.9 × 10⁻^7^; inter-syllable, *t*(35.1) = 5.37, FDR-corrected *P* = 1.6 × 10⁻^5^). These results suggest an AMN-selective role in complex speech motor sequencing. Individual- and site-level stimulation effects were directionally consistent with the aforementioned group-level effects (Supplementary Figs. 7 and 8). AMN stimulation also induced speech errors such as distortions, stuttering and pauses during complex syllable-sequence production, whereas no such errors occurred during no-stimulation trials (two-sided Wilcoxon signed-rank test, *P* = 0.0039; Fig. 3f and Supplementary Table 3). In six of the nine participants who were additionally tested with simple repeated sequences, AMN stimulation did not significantly alter either syllable duration (*P* = 0.932) or inter-syllable duration (*P* = 0.454; Extended Data Fig. 7b). Individual-level analyses likewise detected no significant stimulation effects on either measure (two-sample t-tests; all *P* > 0.31 for syllable duration and all *P* > 0.21 for inter-syllable duration; Supplementary Fig. 9). Together, these convergent task-evoked activations and causal testing using cortical stimulation implicated the AMN in motor sequencing during speech production.

### A fine-grained circuit for speech motor execution

Speech motor execution requires precisely coordinated control of respiratory airflow, laryngeal phonation and orofacial articulation^12,49^. To map these components within the sensorimotor cortex, we designed a four-condition speech-component localizer task comprising speech, respiration, non-speech phonation and non-speech orofacial movement (*n* = 12, 38.7-min task fMRI per participant; Supplementary Fig. 10a). Within the sensorimotor cortex, respiratory (respiration > baseline), phonatory (phonation > respiration) and orofacial motor (orofacial movement > respiration) activation maps showed significant spatial overlap only with the SCAN, larynx and face networks, respectively (Fig. 4a,b; one-sided spatial surrogate tests, FDR-adjusted *P* = 0.009, 0.048 and 0.009, respectively; Supplementary Fig. 11), with no significant overlap for any other map-network pair (all FDR-adjusted *P* > 0.05). An equally weighted combination of these three activation maps approximated the observed overt speech production map in the sensorimotor cortex (Pearson’s *r* = 0.86; permutation test, *P* = 0.001; Fig. 4c), suggesting that speech motor execution could be decomposed to respiration, phonation and articulation that are supported by the SCAN, larynx and face networks, respectively.

**Fig. 4.**
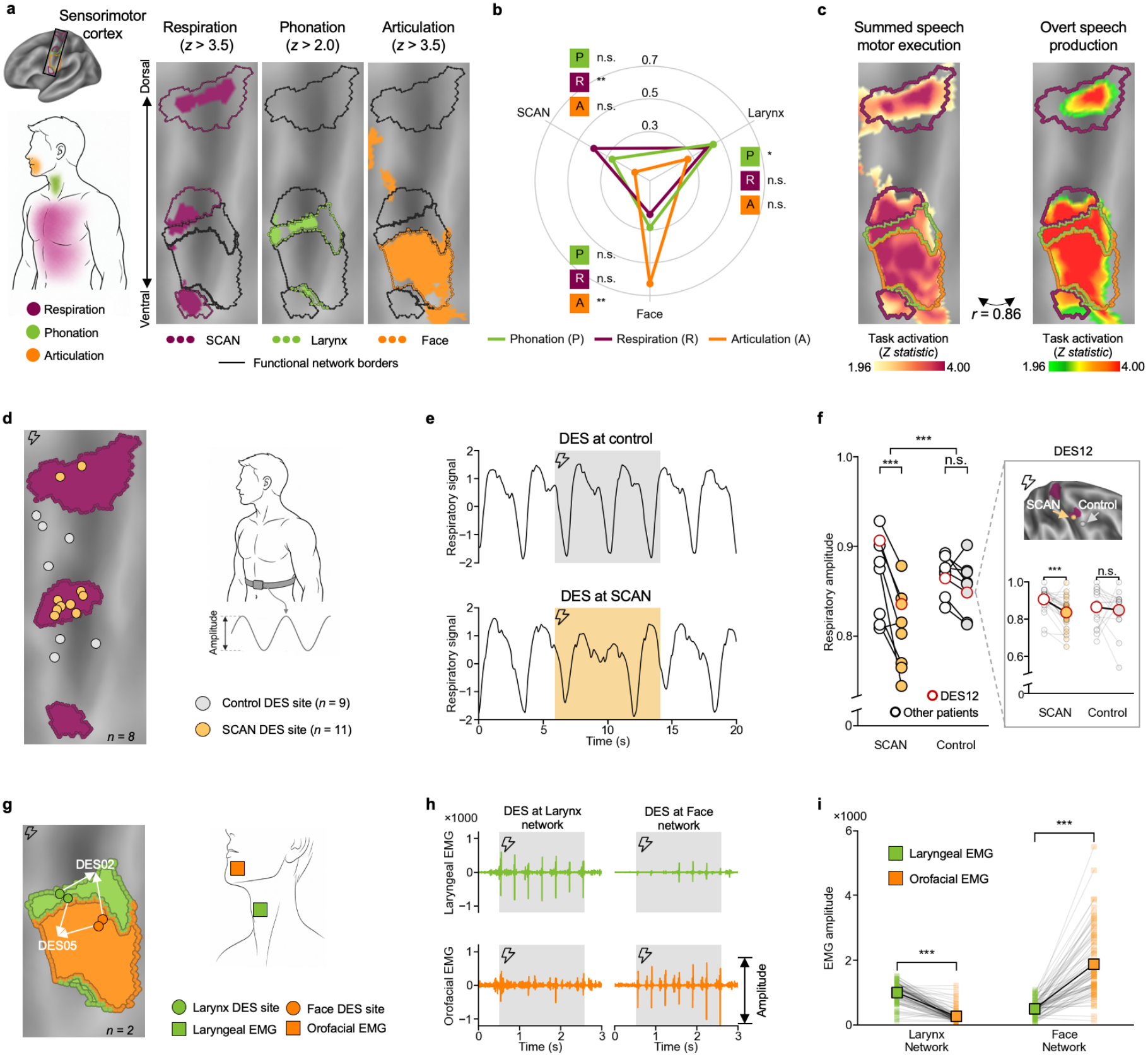
Functional specialization of the SCAN, larynx and face networks during speech motor execution. **a**, Group-average fMRI task activation in the sensorimotor cortex (*n* = 12) for respiration (maroon; respiration > baseline), phonation (green; phonation > respiration) and orofacial movement (orange; orofacial movement > respiration), with SCAN, larynx and face network boundaries overlaid. Black outlines indicate functional network boundaries (SCAN, larynx and face), with the regions functionally labeled using a classic block-design task. **b**, Normalized activation profiles across the SCAN, larynx and face networks for the three contrasts (see Methods). The activation map for each speech motor component showed spatial overlap only with its corresponding network, respiration with the SCAN, phonation with the larynx network and articulation with the face network (one-sided spatial surrogate tests, FDR-adjusted *P* = 0.009, 0.048 and 0.009, respectively), with no significant overlap for any other component–network pair (all FDR-adjusted *P* > 0.05). P, phonation; R, respiration; A, articulation. **c**, Spatial correspondence between the summed speech motor execution map (left) and the observed overt speech-production activation map (right). An equally weighted combination of the three component activation maps was significantly correlated with the observed overt speech-production map in the sensorimotor cortex (Pearson’s *r* = 0.86; permutation test, *P* = 0.001). **d**, Locations of stimulation sites within SCAN (*n* = 11; orange) and adjacent control regions (*n* = 9; grey) across eight participants. Respiratory signals were recorded using an abdominal respiratory belt. **e**, Representative respiratory signals during control-site (top) and SCAN (bottom) stimulation. Grey and yellow shading indicate stimulation periods at control and SCAN sites, respectively; lightning symbols mark stimulation onset. **f**, Respiratory amplitude during stimulation of the SCAN and adjacent control sites in eight participants. Lines connect each participant’s mean amplitude at the prestimulation baseline (white) to the mean during stimulation at SCAN (orange) or control (grey) sites. Amplitude decreased more during SCAN stimulation than during control-site stimulation (LME model, site × stimulation interaction, FDR-adjusted *P* < 0.001). Red outlines identify a representative participant, DES12. The inset shows this participant’s stimulation sites and paired trial measurements, with large circles indicating means across trials. Group contrasts from the linear mixed-effects model were tested using two-sided Satterthwaite t-tests with FDR correction across the three amplitude contrasts. Within DES12, comparisons used uncorrected two-sided paired t-tests. **g**, Stimulation sites within the larynx and face networks in two participants. Laryngeal and orofacial (jaw or oral commissure) electromyographic (EMG) signals were recorded. **h**, Representative laryngeal (top) and orofacial (bottom) EMG signals during larynx-network (left) and face-network (right) stimulation. **i,** EMG amplitudes during larynx-network and face-network stimulation in participant DES02 (see Supplementary Fig. 15 for DES05). Lines connect laryngeal and orofacial EMG responses to the same stimulation pulse (larynx network, *n* = 91 pulses; face network, *n* = 80 pulses). Outlined squares show means across pulses. Larynx-network stimulation elicited larger laryngeal than orofacial EMG responses, whereas face-network stimulation elicited larger orofacial than laryngeal responses (two-sided paired-sample t-tests across pulses, both *P* < 0.001). \**P* < 0.05; \*\**P* < 0.01; \*\*\**P* < 0.001; n.s., not significant.

To further test whether the SCAN contributes directly to respiratory control, we applied intracranial DES during quiet breathing in eight participants. Stimulation was delivered at the 11 individualized SCAN sites and 9 adjacent non-SCAN sensorimotor sites (control sites), while respiratory signals were recorded (Fig. 4d). Stimulation reduced respiratory amplitude and increased respiratory rate at SCAN sites but not at control sites (LME stimulation × site interaction; amplitude, Satterthwaite *t*(324.0) = −4.72, FDR-corrected *P* < 0.001; rate, *t*(324.0) = 3.40, FDR-corrected *P* = 0.0011; Fig. 4e,f and Supplementary Fig. 12). Post hoc comparisons showed that both changes were significant during SCAN stimulation (amplitude, *t*(324.0) = −9.58; rate, *t*(324.0) = 6.52; FDR-corrected *P* < 0.001 for each), whereas neither reached significance during control-site stimulation (amplitude, *t*(324.0) = −1.78, FDR-corrected *P* = 0.077; rate, *t*(324.0) = 0.96, FDR-corrected *P* = 0.34). Individual- and site-level stimulation effects were directionally consistent with the group-level effects (Supplementary Figs. 13 and 14). We additionally compared stimulation of adjacent SCAN and larynx networks in patient DES04. Only SCAN stimulation altered respiratory rate (two-sided paired t-test, *P* = 0.028 and 0.163 for SCAN and larynx networks, respectively; Extended Data Fig. 8). The respiratory role of SCAN was also inferred from clinical evidence in a recent case of progressive Rolandic apraxia^50^. The patient experienced dyspnea (breathlessness) during speaking and eating, and fluorodeoxyglucose positron-emission tomography (FDG-PET) revealed hypometabolic loci within the SCAN (one-sided spatial surrogate test, *P* = 0.001; Extended Data Fig. 9). Together, these results identified a role for the SCAN in complex respiratory control, a core component of speech motor execution.

We next asked whether stimulation of the adjacent face and larynx networks preferentially affected their corresponding motor effectors. Intracranial DES was applied to individualized face- and larynx-network sites in two participants while orofacial (jaw or oral commissure) and laryngeal electromyographic (EMG) signals were recorded simultaneously (Fig. 4g). The evoked EMG responses showed a double dissociation: larynx-network stimulation preferentially increased laryngeal EMG amplitudes, whereas face-network stimulation preferentially increased orofacial EMG amplitudes although the electrodes are spatially adjacent to each other (Fig. 4h; Supplementary Video 4). This pattern was consistently observed in both DES02 (two-sided paired-sample t-tests comparing laryngeal with orofacial EMG amplitudes across individual stimulation pulses, larynx network: *t* = 20.59; face network: *t* = −13.18; both *P* < 0.001; Fig. 4i) and DES05 (larynx network: *t* = 6.32; face network: *t* = −11.56; both *P* < 0.001, Supplementary Fig. 15). These findings support effector-specific roles in speech motor execution for the larynx and face networks.

### Tripartite pathways of frontal speech networks

Parallel processing chains of functional networks are widely distributed in the association cortex^51^. In speech production, the LANG, AMN and SCAN were juxtaposed in each of the SFG, MFG and IFG (Fig. 5), so we examined whether they formed such chains, following the same spatial order and temporal cascade in each region. For each anatomical region, the functional patches belonging to the different networks were closely juxtaposed and followed the same anterior-to-posterior ordering (LANG, AMN, SCAN) in both group-average and individualized functional maps (Fig. 5 and Extended Data Fig. 10; permutation tests, all *P* < 0.001 for SFG and IFG, *P* < 0.005 for MFG). Moreover, the functional patches from the three networks in each anatomical region also consistently followed the LANG-AMN-SCAN temporal order (Fig. 5 and Supplementary Fig. 16, permutation test, all *P* < 0.001 for SFG, MFG and IFG, with the superior SCAN patch excluded owing to insufficient ECoG electrode sampling). The three chains thus form spatiotemporally ordered tripartite frontal pathways for speech production, extending the previously proposed dual pathways^52^, which correspond to the middle and inferior ones here.

**Fig. 5.**
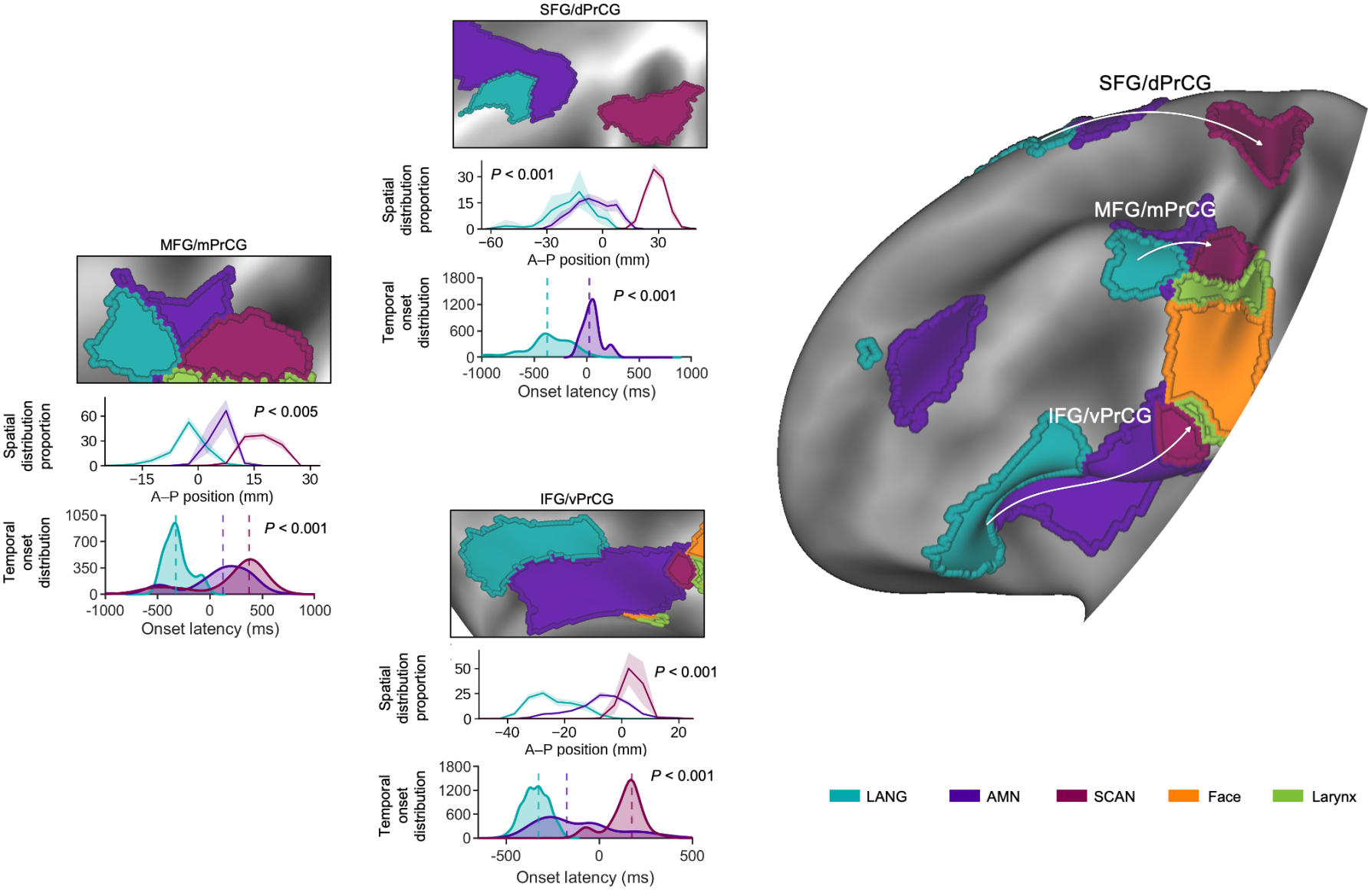
Spatial and temporal organization of three frontal LANG–AMN–SCAN pathways. The rightmost cortical map shows the frontal portions of the LANG (cyan), AMN (purple), SCAN (maroon), face (orange) and larynx (green) networks. Three white arrows indicate anterior-to-posterior pathways from LANG through AMN to SCAN in the superior (SFG/dPrCG), middle (MFG/mPrCG) and inferior (IFG/vPrCG) frontal regions. For each pathway, an enlarged view of the flattened cortical map shows the spatial arrangement of patches belonging to LANG, AMN and SCAN. The upper plot shows the positions of these patches along the anterior–posterior axis, and the lower plot shows the onset latency distributions of ECoG responses in the corresponding patches. Across all three pathways, the patches were consistently arranged from anterior to posterior in the order LANG–AMN–SCAN (permutation test, all *P* < 0.005). Response onset latencies showed a corresponding temporal ordering among the sampled networks (permutation test, all *P* < 0.001). The superior SCAN patch was excluded from the SFG/dPrCG temporal analysis owing to insufficient electrode sampling. SFG, superior frontal gyrus; MFG, middle frontal gyrus; IFG, inferior frontal gyrus; dPrCG, mPrCG and vPrCG, dorsal, middle and ventral precentral gyrus, respectively.

This anterior-to-posterior organization may reflect the evolutionary history of the chains. The AMN and SCAN, which govern more basic and ancient functions such as complex breathing, arousal, interoception and axial movement^41,42^, may form an old evolutionary anchor. Effector-specific networks, such as the larynx and face networks, may have specialized from this anchor posteriorly, in caudal motor cortex that is phylogenetically newer than rostral motor cortex^53^, whereas LANG may have emerged anteriorly in cortex that became untethered from the anchor during cortical expansion^54^.

### An ancient network scaffold for speech

A long-standing question in the evolution of speech is whether its cortical networks arose *de novo* in humans or evolved from networks already present in ancestral primates. Our findings favor the latter. Retrograde tract-tracing data in the common marmoset^55^ (*Callithrix jacchus*), a New World monkey, revealed connectivity patterns resembling the human face network, SCAN and AMN (Extended Data Fig. 11 and Supplementary Fig. 17). The marmoset also showed the distributed frontotemporal connectivity that characterizes the human LANG, suggesting a possible LANG homologue. Anterograde tracing in an independent dataset, together with diffusion tractography, further revealed an arcuate fasciculus homologue linking marmoset area 45 with posterior superior temporal cortex^56^, in line with the frontotemporal connectivity pattern of area 45 in the retrograde data (Extended Data Fig. 11g). Strikingly, even the tripartite organization of the frontal speech-production pathways (Fig. 5) was present in the marmoset (Extended Data Fig. 11). The arcuate fasciculus, the frontotemporal white-matter pathway for language, was found in marmoset^56^ and all great apes^57^. If these correspondences reflect homology, the network scaffold for speech was already in place in the last common ancestor of humans and marmosets more than 40 million years ago^58^, long before speech itself emerged^59^.

A conserved network scaffold, however, need not imply conserved function. Some networks of this inherited scaffold may have been refined and specialized for the new demands of speech. At the effector level, the human laryngeal motor cortex has acquired direct projections to laryngeal motoneurons in the nucleus ambiguus, which are sparse or absent in non-human primates^12,49,60–62^. Such changes could have specialized the larynx network for learned, voluntary control of phonation, while the face network may have been specialized for increasingly precise coordination of the lips, tongue and jaw in articulation. The LANG may likewise have been specialized from an ancestral communicative function. In the marmoset, its frontotemporal pathway already targets regions engaged during vocal exchanges, whereas its extension into the middle and inferior temporal gyri, likely supporting semantic and lexical retrieval, is unique to humans^56^. This specialization may have enabled the acquisition and productive combination of learned words, a capacity far beyond the diverse but finite call repertoire of marmosets^63^.

Other networks may instead have been exapted for speech^64^, co-opted for this new use while retaining their core functions. The SCAN, proposed to be relatively expanded in humans^41^, is positioned to coordinate voluntary breathing with phonatory and articulatory actions, meeting the demand of speech for finely controlled exhalation sustained across long utterances^65^. At the level of action planning, Hickok and colleagues proposed that the dorsal precentral speech area, located between area 55b and the dorsal laryngeal motor cortex, evolved from a premotor system for goal-directed orienting rather than from vocal control^52^, and precision mapping places it in a network distinct from the canonical LANG^40,66^. This origin fits the AMN, whose core function is goal-directed action^42^, better than a language or effector network, and in our individual maps the area lies within or next to the AMN. What separates a speaking brain from a calling one may thus lie more in the refinement and reuse of an inherited scaffold than in new networks. Together, our findings suggest that human speech was built largely on an ancient primate network scaffold that was specialized and exapted for speech.

### Speech relies on networks for goal-directed action

The AMN and SCAN may thus have been exapted for speech rather than newly specialized, and their contributions to speech production can be understood within their broader roles in goal-directed behavior. The AMN supports general action planning, translating selected goals and representations into plans for subsequent motor execution^42,67^. Speech motor sequencing is one expression of this function, organizing linguistic representations into ordered articulatory plans. Consistent with this role, AMN activity followed LANG activity and preceded SCAN activity, with directed interactions from the LANG to the AMN and from the AMN to the SCAN (Fig. 2c,d). This transformation may also involve a small network adjacent to both the LANG and the AMN, recently shown by PFM to be specialized for phonological processing^60^, which may convert lexical representations into phonological codes for the AMN to sequence. Its interdigitation with neighboring networks has made it difficult to resolve^60^, so its role in speech production remains to be established by finer-grained mapping.

This framework also offers an interpretation of the engagement of AMN during reading aloud, writing and sign-language production^68–70^, all of which require linguistic content to be organized into sequences of vocal or manual actions. The SCAN may complement this transformation by coordinating actions with the physiological adjustments required for their execution. Its recruitment in movement planning, axial muscle contraction, posture and internal physiology supports a broader integrative role in action control^41^. In speech, the SCAN may anticipatorily coordinate breathing in preparation for each utterance, timing inspirations and scaling their depth to the length of what is about to be said^4^. Together, these findings suggest that speech motor sequencing and respiratory coordination reflect the task-specific expression of broader AMN and SCAN functions in action planning and physiological coordination, respectively.

### Networks reconcile regional findings

The C-STiM speech atlas reconciles the multiple and inconsistent functions attributed to single frontal regions, extending to speech production the view that anatomical regions are not functional units^35,36^. Because each region contains juxtaposed patches of different networks in individuals, its observed function depends on which network is sampled. In the medial SFG, LANG and AMN patches may underlie the roles of the pre-SMA and SMA in word selection^19^ and speech initiation^18,21,22^. In the MFG/mPrCG, adjacent LANG, AMN, SCAN and larynx patches (Extended Data Fig. 1) can account for its roles in language processing^24,71^, syllable sequencing^2,72^, and respiratory and laryngeal control^26^. From the posterior IFG to the adjacent ventral precentral gyrus, patches of the LANG, AMN and face network follow one another from anterior to posterior (Fig. 5). Because these boundaries vary across individuals, stimulation there can reach any of the three networks, producing anomia^17,73^, slowed speech and response errors^29,74^, or speech arrest^16,17,30^. Conversely, distant regions linked to speech motor planning, including the SFG, posterior IFG and MFG, and anterior insula^1,18,74–77^, each contain AMN patches next to LANG in individuals (Fig. 5). Yet in our data the AMN, not the LANG, tracked sequence complexity (Fig. 3), suggesting that their functions, previously modeled as interacting components of speech motor sequencing^78,79^, are carried by a single network. By delineating such network boundaries in individual brains, the atlas provides a common frame for aligning findings across individuals and studies.

The atlas also points to a largely hierarchical organization of speech production. At the network level, the LANG, AMN and SCAN form three parallel frontal pathways that share a common spatiotemporal order, extending the dual motor coordination model^52^ with an additional superior frontal pathway. Within each network, patches are likely to share broadly similar functions^80,81^ but may still differ subtly, as suggested by the variation in response onsets across patches of the same network, which nonetheless remained nested within the network-level order (Extended Data Fig. 5). The atlas thus provides a macroscale framework for future work. An approach that starts from networks rather than anatomical regions will enable studies that progressively dissect each network into its functional patches and local neuronal populations in order to identify more specific functions, as has been reported for the face-patch system^82,83^.

### Mapping speech networks to symptoms and targets

Each network, when damaged, yields its own specific speech-related symptoms. Damage to LANG impairs word retrieval and sentence formulation, as after stroke^84,85^ and in primary progressive aphasia^86^. Transient anomia follows transcranial magnetic stimulation (TMS) or intraoperative DES of LANG^17,73^ as in our patients who failed to name pictures but still produced the carrier phrase. Damage to the AMN disrupts speech motor planning and sequencing, yielding slow and segmented speech, a hallmark of apraxia of speech. AMN stimulation prolonged syllables and inter-syllable intervals in our patients and previous reports^2^, and the lesion-network map resembled the speech-motor activation pattern. The same symptoms follow lesions of the anterior insula^76^, resection of the posterior MFG^71,72^ and degeneration of the superior lateral premotor cortex and supplementary motor area^87,88^, all within the AMN. Damage to the SCAN disrupts breath support for speech. SCAN stimulation altered breathing, Rolandic degeneration overlapping the SCAN caused dyspnea during speaking^50^, and respiratory dysfunction already in Parkinson’s original 1817 description is common in Parkinson’s disease^89^, a SCAN disorder^90^. Disruption of the larynx network impairs phonation. Larynx-network stimulation selectively affected laryngeal muscles, stimulation of the dorsal laryngeal motor cortex evokes involuntary vocalization^27,91^, and abnormal laryngeal motor cortex function is implicated in the strained, interrupted voice of spasmodic dysphonia, a disorder specific to speech^92^. Damage to the face network impairs articulation. Face-network stimulation selectively affected orofacial muscles, small ventral precentral lesions produce slurred articulation with intact language^7^, and bilateral opercular lesions abolish voluntary articulation altogether^93^. Because these networks lie side by side along each frontal chain, lesions often span several of them, explaining why these symptoms can occur alone, yet frequently co-occur.

Linking speech symptoms to cortical networks also identifies targets for precision surface brain stimulation^94^. TMS of an individualized LANG target in the SFG improved language recovery after stroke^95^, stimulation of the laryngeal motor cortex reduced voice perturbation in spasmodic dysphonia^96^, and stimulation of the orofacial motor cortex improved articulation in dysarthria after stroke and PD^97,98^. Efficacy depends on targeting the correct network. In PD, stimulation of the individualized SCAN doubled efficacy compared with adjacent cortex^90^. Because speech networks lie within millimeters of each other along each frontal chain, individualized network maps are needed to match each patient’s symptoms to the underlying network^99,100^. They also reveal new targets, such as the AMN for apraxia of speech, for which network-targeted stimulation has rarely been tested.

Individualized network maps could additionally guide speech brain–computer interfaces (BCIs), which decode attempted speech primarily from ventral sensorimotor cortex^101–104^. Mapping the face and larynx networks before surgery could guide electrode placement over the networks that carry articulatory and phonatory signals, including the pitch information needed to restore prosody and lexical tone^6,27,105,106^. The SCAN could add respiratory signal, which sets loudness and segments speech into breath groups but remains largely unexploited by current decoders. When effector networks are themselves damaged, as in cortical stroke, the AMN and LANG could provide alternative sources of speech sequence and content.

### Integrating space, time and causality through networks

Beyond speech, C-STiM offers a general paradigm for human neuroscience. Understanding how the human brain supports behavior requires knowing where function is organized, when it unfolds and what causally depends on it. These three dimensions have largely been studied with separate approaches and rarely combined within a single framework. Our recent study of Parkinson’s disease, which combined precision functional mapping, intracranial recording, deep brain stimulation and TMS in a single study^90^, and recent work targeting intracranial stimulation to individually defined networks^107^, served as precursors of such integration. Precision functional mapping resolves the spatial organization of functional networks in individuals^31–34^, but its temporal resolution is limited and it does not by itself test causal roles. Intracranial recording captures neural dynamics on a millisecond timescale, and electrical stimulation provides direct causal evidence, but both have typically referenced their findings to anatomical regions^1,15–17^. Because each region contains patches of different networks that vary across individuals (Extended Data Fig. 1), this has contributed to heterogeneous findings^16,17,30^. C-STiM integrates these approaches by using functional networks as a common reference frame for spatial, temporal and causal evidence. Here, integrating the three dimensions within the same network frame resolved how the speech networks are arranged (Figs. 1 and 5), in what order they interact (Fig. 2) and which function each causally supports (Figs. 3 and 4). It also revealed that speech relies on general action networks as well as language-specific ones, a conclusion that would be difficult to reach from anatomical regions alone. The same approach could be extended to memory, emotion, decision-making and other cognitive functions, bringing human neuroscience closer to understanding how interacting networks give rise to behavior.

**Extended Data Fig. 1.**
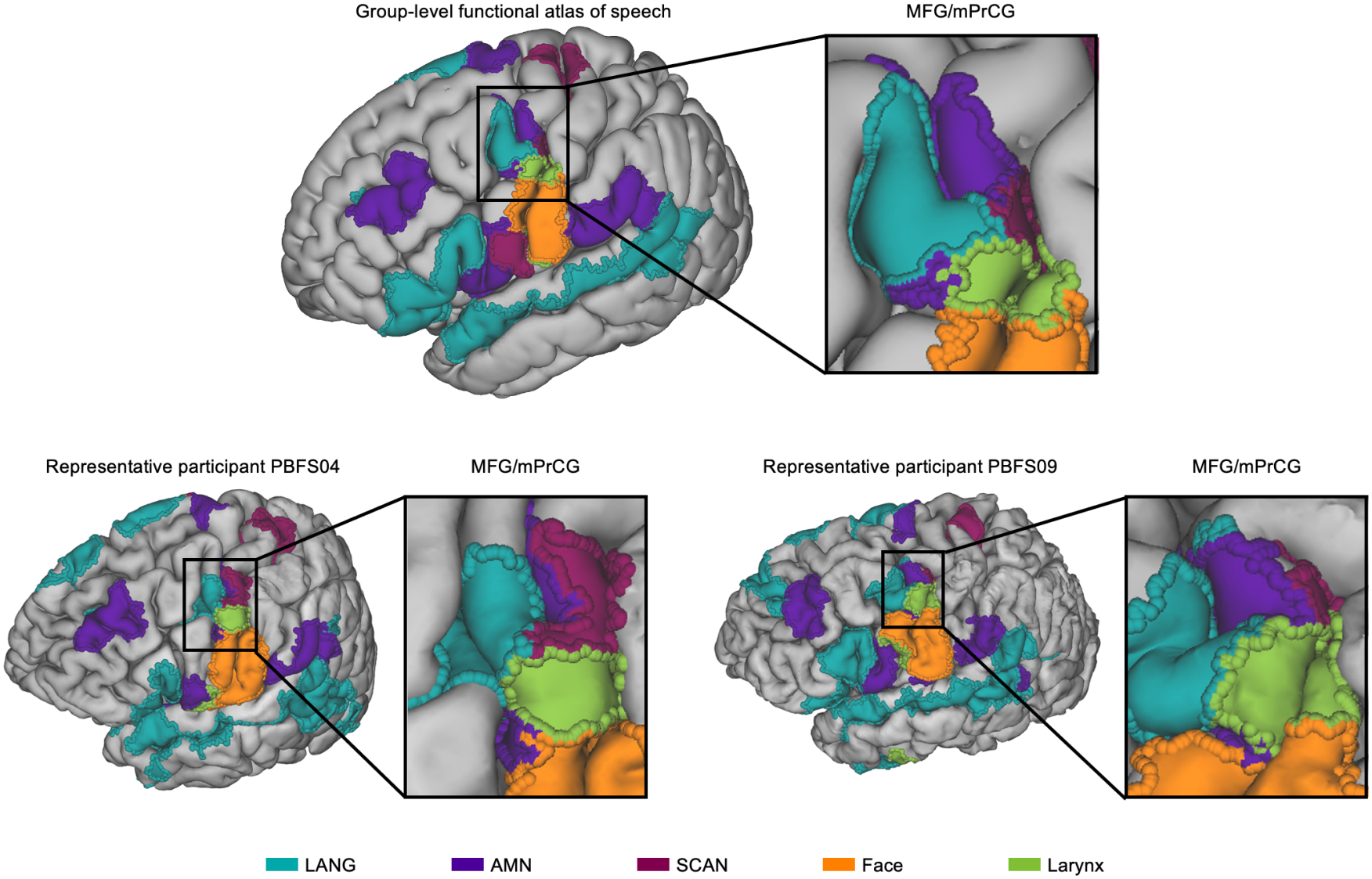
Juxtaposition of five speech-production networks at the middle frontal–precentral junction. Lateral views of the left hemisphere show the group-level functional atlas on the MNI152 template (top) and individualized network maps on the native cortical surfaces of two representative participants, PBFS04 (bottom left) and PBFS09 (bottom right). Black boxes mark the junction of the middle frontal gyrus (MFG) and middle precentral gyrus (mPrCG), which is enlarged to the right of each brain. In all three maps, patches of the language (LANG, cyan), action-mode (AMN, purple), somato-cognitive action (SCAN, maroon), face (orange) and larynx (green) networks lie next to one another, although their local boundaries vary across individuals.

**Extended Data Fig. 2.**
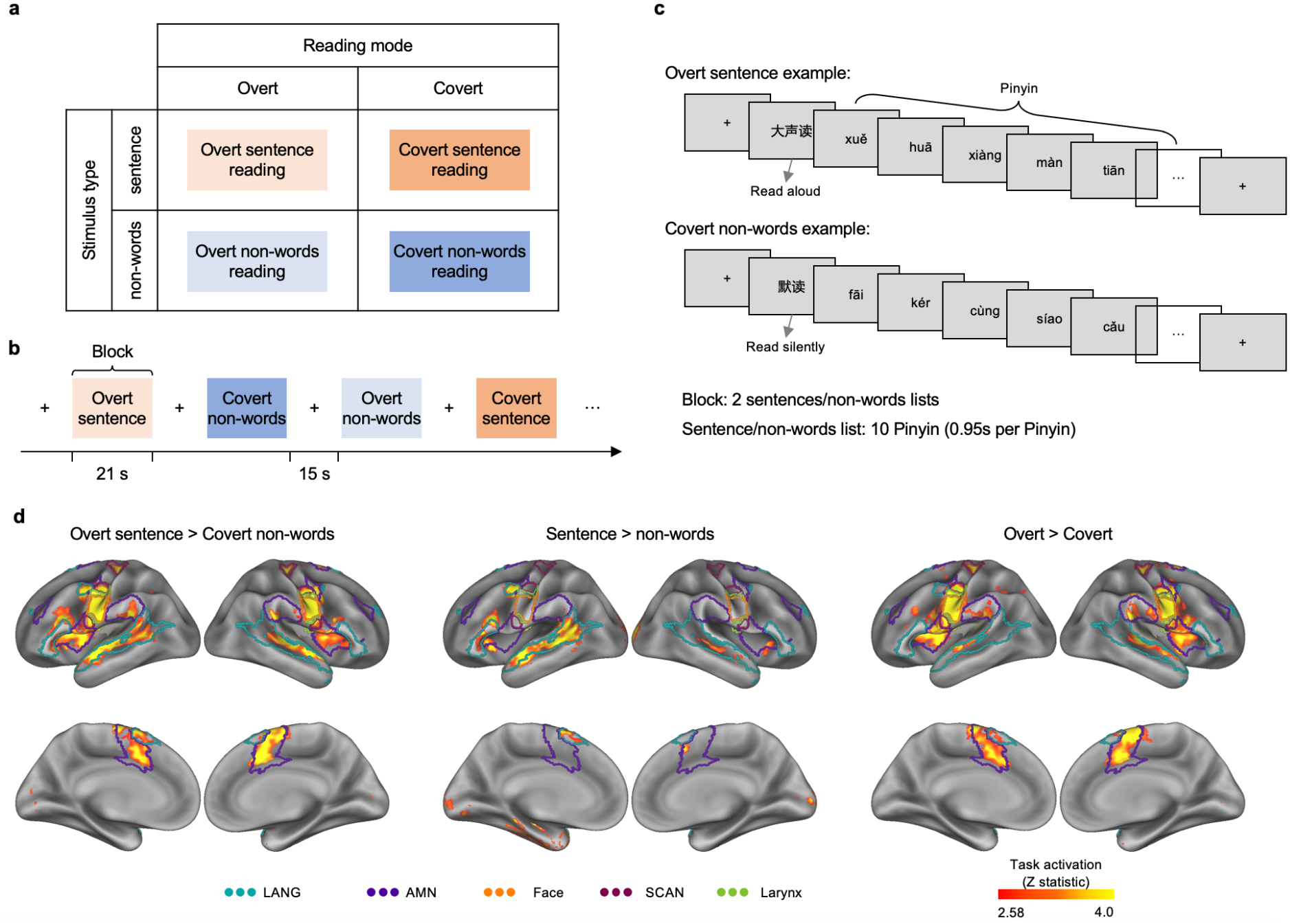
Task design of the speech production localizer and group-level activation maps. **a**, The 2 × 2 factorial localizer crossed stimulus type (sentences vs. non-words) with reading mode (overt vs. covert reading). Orange and blue indicate sentences and non-words, respectively; lighter and darker shades indicate overt and covert reading, respectively. **b,** Representative block sequence. Each run contained eight blocks, with two blocks per condition presented in a pseudorandomized order. Each 21-s task period was followed by a 15-s fixation baseline. **c,** Example stimuli and presentation sequence within a block. A reading-mode cue preceded two sentences or non-words, each containing 10 syllables. The syllables were presented sequentially in Pinyin at 0.95 s per syllable, with a 2-s fixation interval between the two sentences or lists. Participants read aloud or silently according to the cue. All 12 participants completed nine runs, yielding 48.6 min of task fMRI per participant. **d,** Group-level cortical activation maps for overall speech production (overt sentence reading > covert non-words reading; left), speech content (sentences > non-words, averaged across reading modes; middle) and speech motor processing (overt > covert reading, averaged across stimulus types; right). Colored outlines indicate the LANG, AMN, SCAN, face and larynx network boundaries.

**Extended Data Fig. 3.**
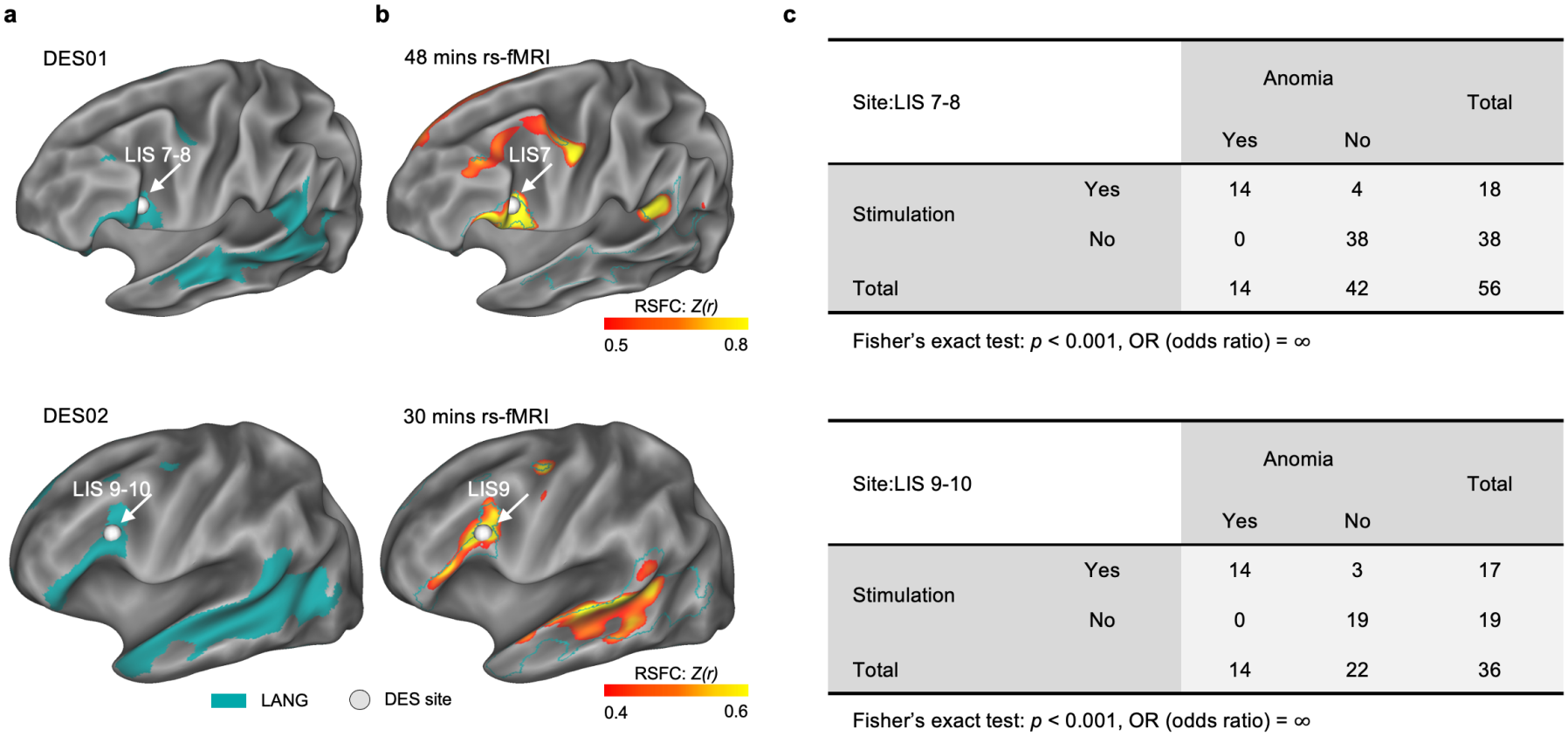
LANG stimulation induces anomia during picture naming. **a**, Individualized LANG maps and stimulation sites in participants DES01 (top) and DES02 (bottom). White markers and arrows indicate stimulation sites LIS7-8 in DES01 and LIS9-10 in DES02. **b**, Seed-based resting-state functional connectivity (RSFC) maps for the corresponding stimulation sites, estimated from 48 min of rsfMRI in DES01 and 30 min in DES02. **c**, Participant-specific contingency tables showing the occurrence of anomia in stimulation and no-stimulation trials. Anomia occurred in 14 of 18 stimulation trials in DES01 and 14 of 17 stimulation trials in DES02, compared with 0 of 38 and 0 of 19 no-stimulation trials, respectively. Anomia occurred more frequently during stimulation than during no-stimulation trials in both participants (two-sided Fisher’s exact tests, both *P* < 0.001; odds ratio = ∞ for each participant).

**Extended Data Fig. 4.**
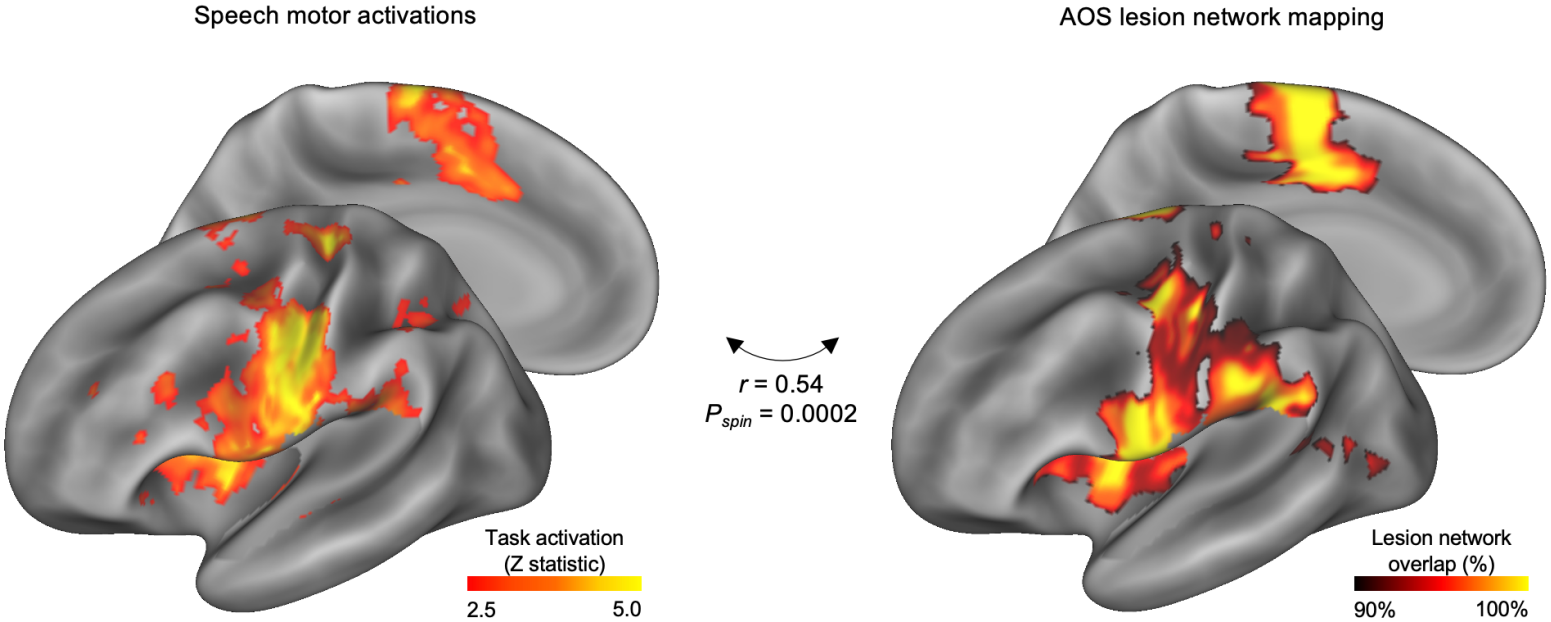
Spatial correspondence between speech-motor activation and the apraxia-of-speech lesion network. Group-level cortical activation for the overt > covert reading contrast (left) shows significant spatial similarity with the sensitivity map of rLNM derived from 28 lesions associated with apraxia of speech (right, Pearson’s *r* = 0.54, spin-test *P* = 0.0002). The auditory network was masked out to minimize contributions from auditory feedback during self-generated speech.

**Extended Data Fig. 5.**
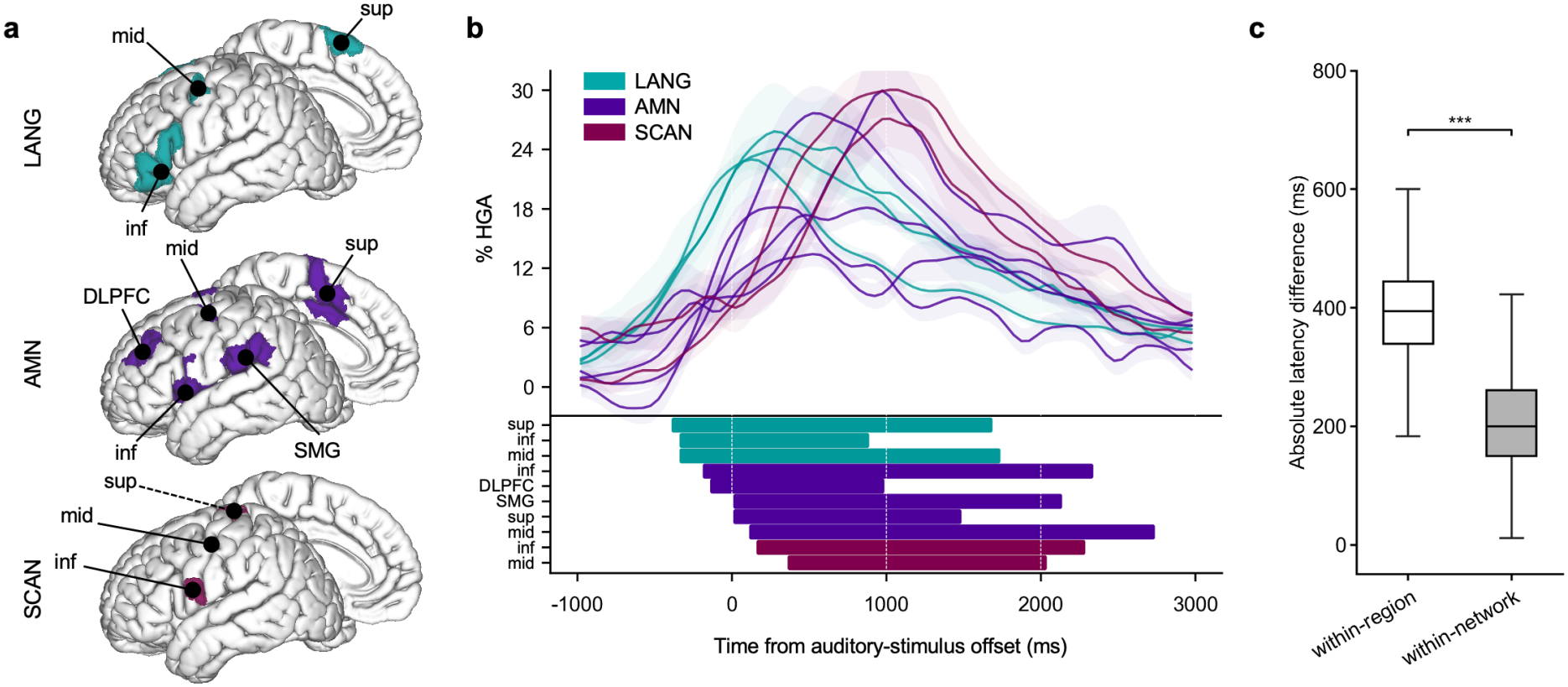
Regional and network-level temporal profiles during auditory naming. **a**, Cortical locations of the patches analyzed within the LANG, AMN and SCAN. Black dots mark the representative locations of each patch. sup, superior; mid, middle; inf, inferior; DLPFC, dorsolateral prefrontal cortex; SMG, supramarginal gyrus. **b,** Patch-level high-gamma activity (HGA; 70–110 Hz) aligned to auditory-stimulus offset (0 ms). Colored horizontal bars at the bottom indicate periods of significant activation above baseline. The left edge of each bar marks the onset latency of the corresponding HGA response. Only patches containing at least five responsive electrodes from at least five participants were used for analysis, so the superior SCAN patch was excluded in the analysis. **c,** Absolute differences in HGA onset latency between patches of different networks within the same anatomical region (within-region) or within the same functional network (within-network). In each of 5,000 bootstrap iterations, electrodes were resampled with replacement within each patch. Patch onset latency was defined as the first time point at which the mean resampled HGA remained more than 10% above baseline for at least 300 ms. Within-region differences were averaged across all pairs of patches from different functional networks within each anatomical region and subsequently across the three regions with equal weighting. Within-network differences were averaged across all pairs of patches from different anatomical regions within each functional network and subsequently across the three networks with equal weighting. Boxes show the median and interquartile range of the bootstrap distributions. The median within-region difference was greater than the median within-network difference (two-sided permutation test, 5,000 permutations, \*\**P* < 0.001).

**Extended Data Fig. 6.**
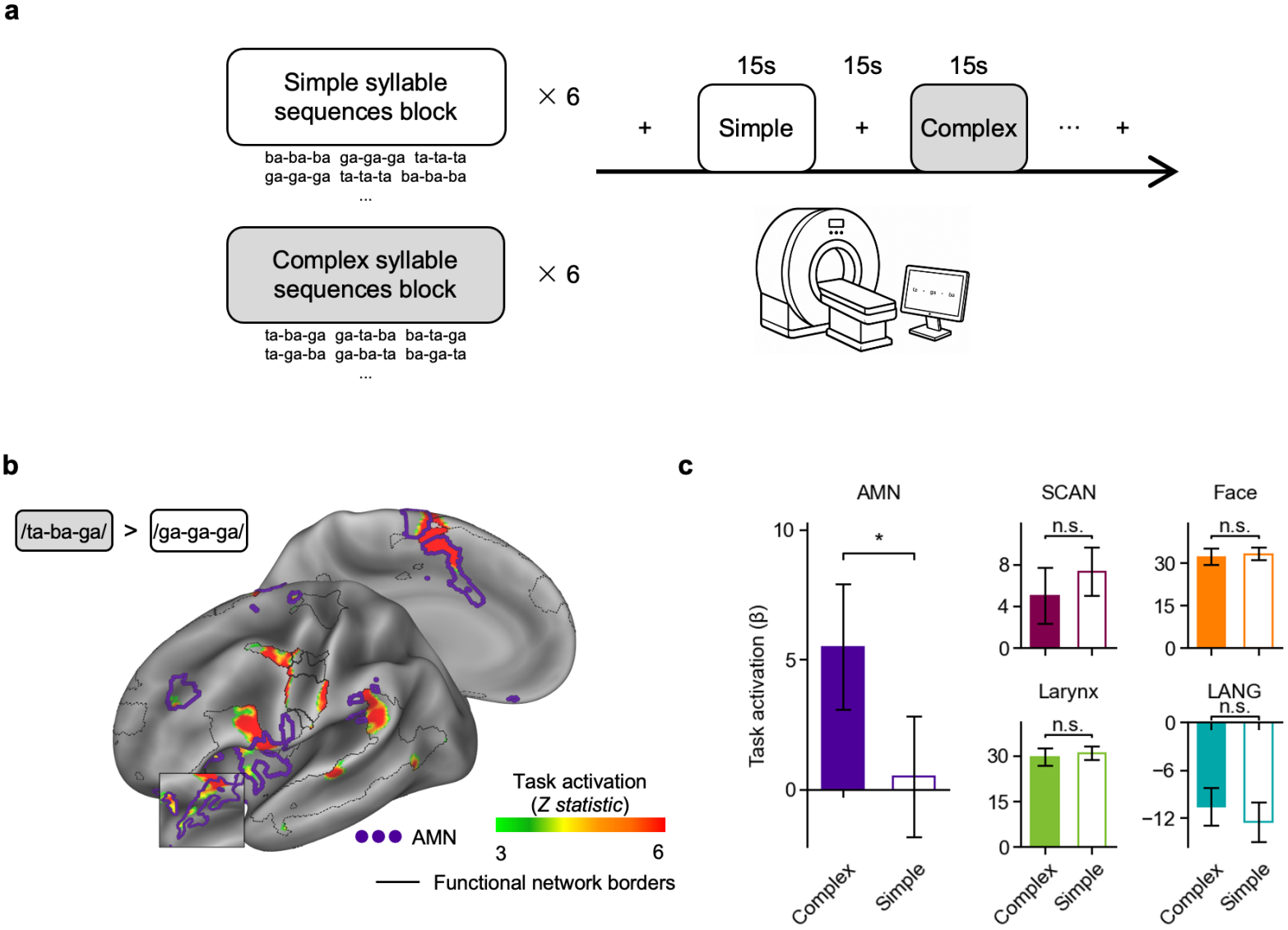
Task design and network responses to syllable-sequence complexity in an individual participant. **a**, Design of the fMRI task comparing simple and complex syllable-sequence production. Simple sequences repeated the same syllable within each trisyllabic item, whereas complex sequences required transitions between different syllables. Participants read the visually presented sequences aloud. Each run contained six simple and six complex blocks. Each task block comprised three sequences presented for 5 s each and was followed by a 15-s fixation period. **b,** Cortical task activation for the complex > simple syllable-sequence production contrast in participant PBFS03, restricted to the individualized five-network speech-circuit mask. Purple outlines indicate AMN boundaries; black outlines indicate the other speech-production network boundaries. **c,** Task activation during complex (filled bars) and simple (open bars) sequence production within the individualized AMN, SCAN, face, larynx and LANG networks in PBFS03. Bars show mean run-level β estimates, and error bars indicate the standard error of the mean (s.e.m.) across 16 paired runs. Complex sequences elicited greater AMN activation than simple sequences (two-sided Wilcoxon signed-rank test, FDR-adjusted *P* = 0.017), with no significant differences in the other four networks. Benjamini–Hochberg FDR correction was applied across the five networks. *FDR-adjusted *P* < 0.05; n.s., not significant.

**Extended Data Fig. 7.**
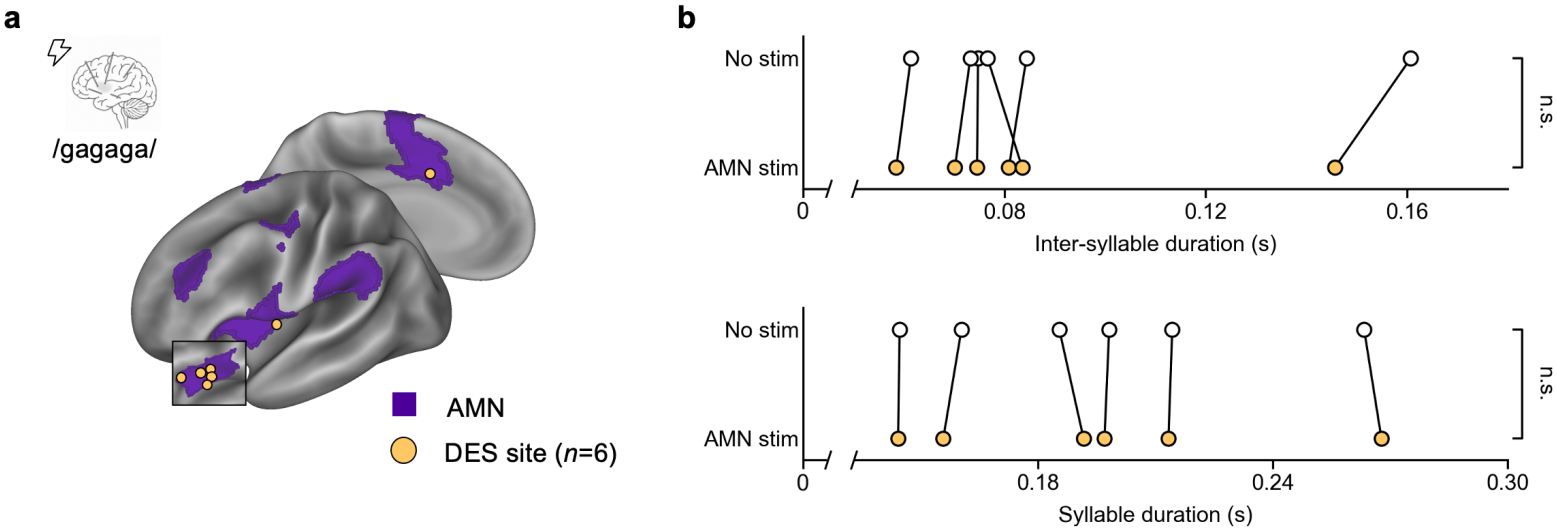
AMN stimulation during simple syllable-sequence production. **a**, AMN boundaries (purple) and stimulation sites (orange) for the simple syllable-sequence task in six participants. Participants produced sequences composed of repeated-syllable items, such as /bababa-tatata-gagaga/. **b,** Participant-level mean inter-syllable durations (top) and syllable durations (bottom) during no-stimulation (white) and AMN-stimulation (orange) trials. Each line represents a participant. Stimulation effects were assessed separately for each duration measure using linear mixed-effects models, with condition as a fixed effect and random intercepts for participant and trial nested within participant. Neither inter-syllable duration nor syllable duration differed significantly between conditions (two-sided Satterthwaite t-tests, *P* = 0.454 and *P* = 0.932, respectively). *P* values are uncorrected. n.s., not significant.

**Extended Data Fig. 8.**
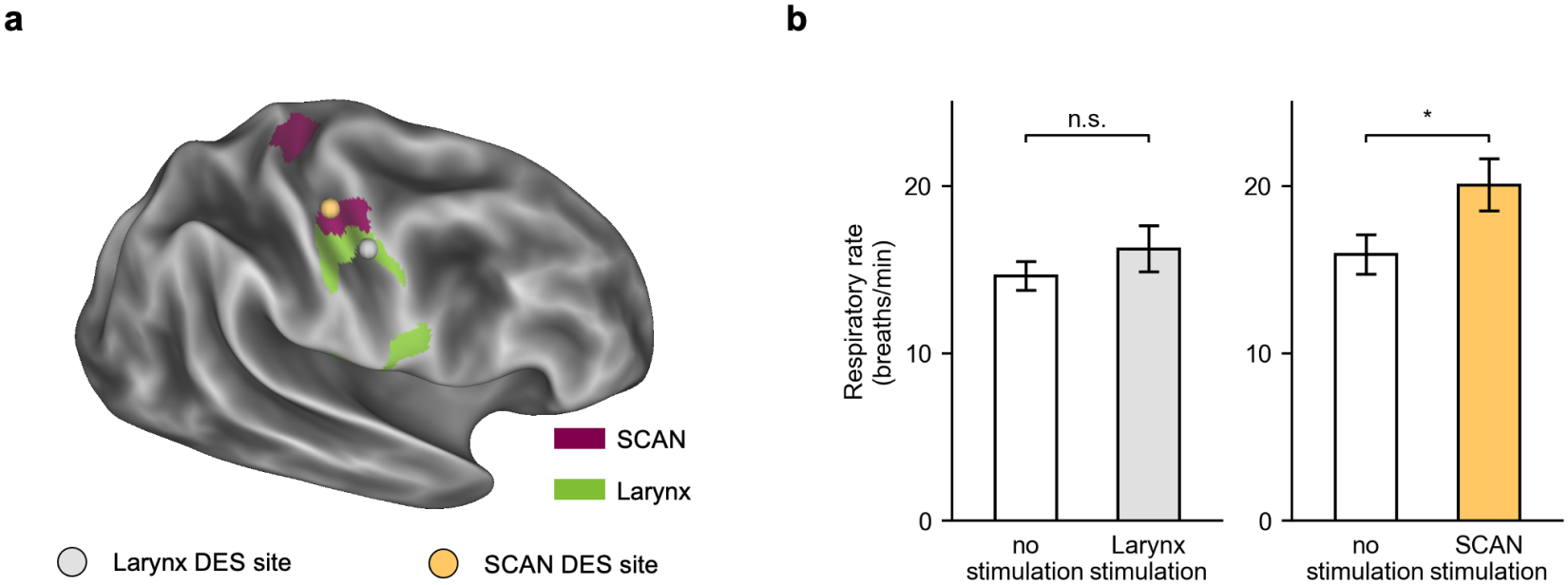
Respiratory-rate responses to SCAN and adjacent control-site stimulation. **a**, Direct electrical stimulation (DES) sites in participant DES04 within the individualized SCAN (maroon) and larynx (green) networks. range and grey markers indicate the SCAN site and the adjacent larynx-network control site, respectively. **b,** Respiratory rates during no stimulation (white), larynx-network stimulation (grey; left) and SCAN stimulation (orange; right). Bars show mean respiratory rates, and error bars indicate the standard error of the mean (s.e.m.) across matched respiratory trials within each site (larynx, 12 pairs; SCAN, 10 pairs). Respiratory rate increased during SCAN stimulation relative to no stimulation (two-sided paired t-test, *P* = 0.028), whereas the corresponding comparison at the larynx-network control site was not significant (*P* = 0.163). *P* values are uncorrected. \**P* < 0.05; n.s., not significant.

**Extended Data Fig. 9.**
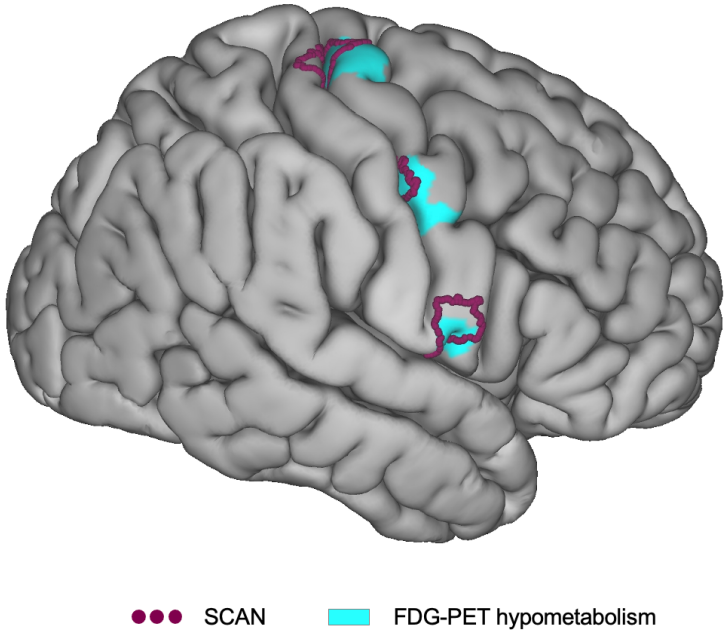
Spatial correspondence between SCAN regions and hypometabolism in progressive Rolandic apraxia. Reported hypometabolic regions in a patient with progressive Rolandic apraxia showed significant spatial similarity with the right-hemisphere SCAN (one-sided spatial surrogate test, *P* = 0.001). The patient experienced dyspnea (breathlessness) while speaking and eating. Blue regions represent peak locations of hypometabolism based on the patient’s published ^18^F-fluorodeoxyglucose positron-emission tomography (FDG-PET) map^50^. Maroon outlines indicate SCAN boundaries.

**Extended Data Fig. 10.**
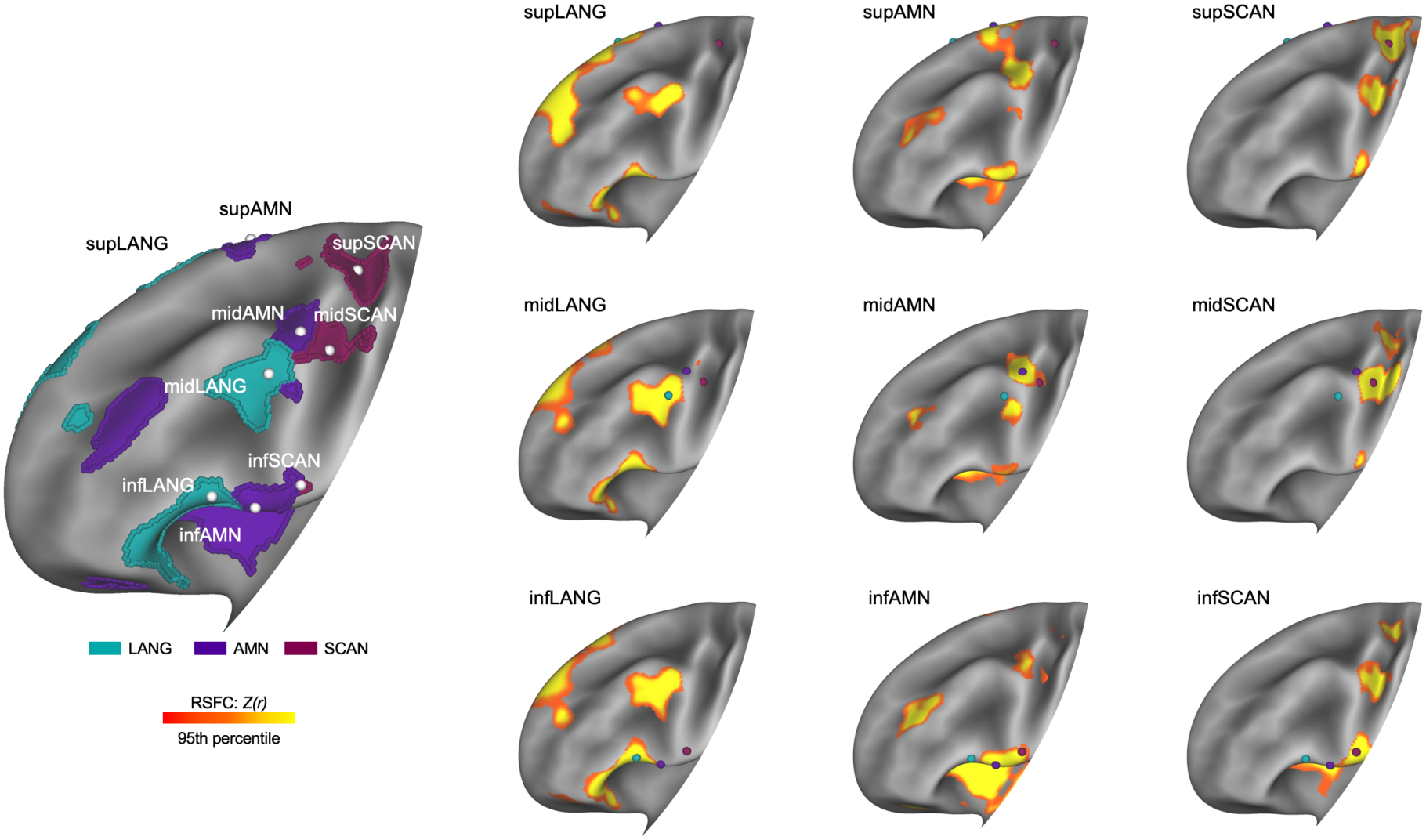
Resting-state functional connectivity of neighboring LANG, AMN and SCAN patches across three frontal pathways. Left, seed locations within the LANG, AMN and SCAN networks in the superior (sup), middle (mid) and inferior (inf) frontal regions in a representative participant PBFS04. White markers indicate the nine seeds. Right, seed-based resting-state functional connectivity (RSFC) maps, with rows corresponding to frontal pathways and columns to networks. Colored markers indicate the corresponding network seed locations. Warm colors indicate Fisher’s z-transformed Pearson’s correlation coefficients; maps are thresholded at the 95th percentile. Spatially adjacent seeds within each frontal pathway show distinct distributed connectivity patterns corresponding to their respective networks.

**Extended Data Fig. 11.**
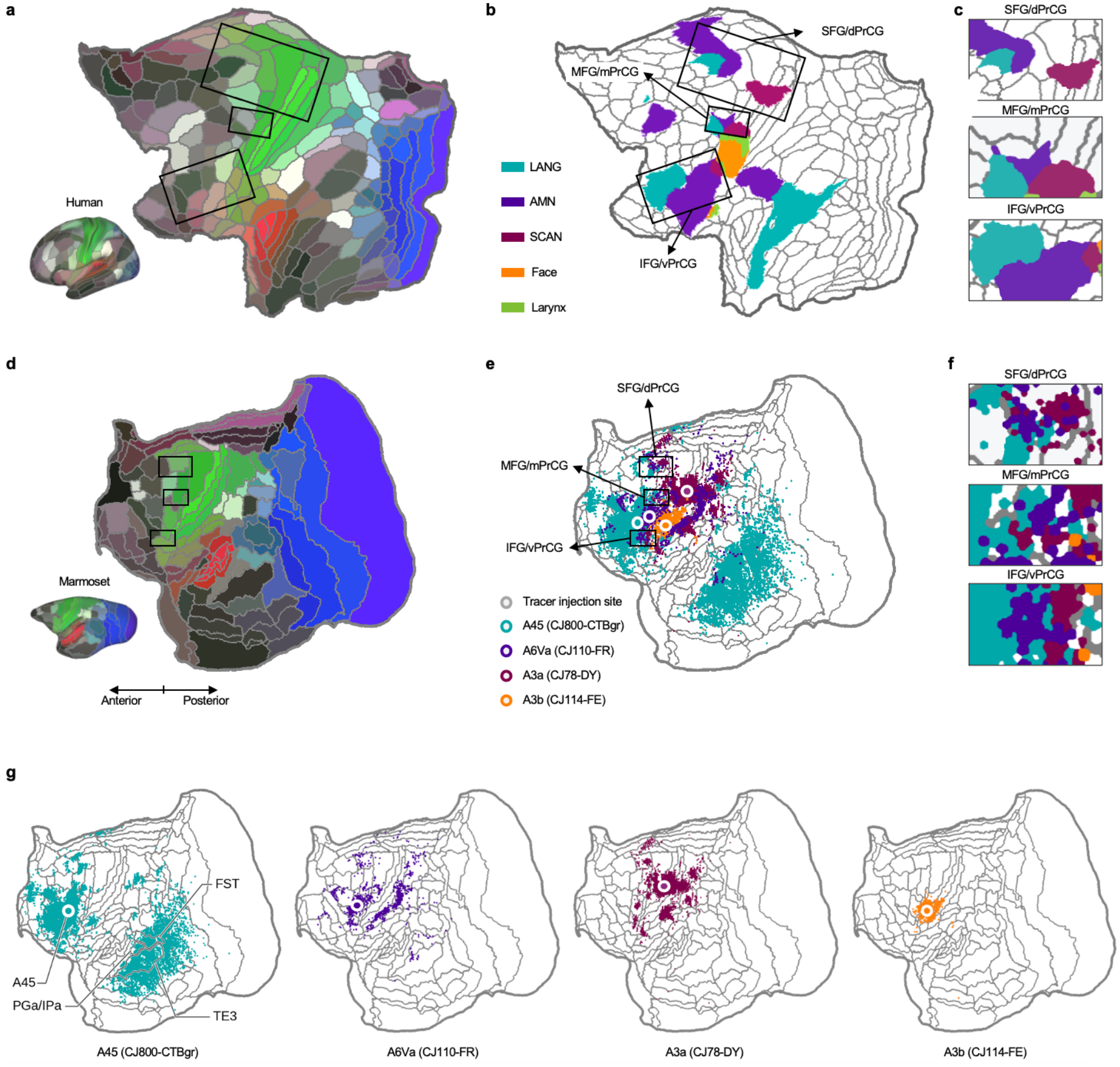
Human speech-production networks and tracer-defined cortical connectivity in the common marmoset. **a**, Human left-hemisphere cortical parcellation^24^ shown on a flat map and an inflated surface (inset). **b,** Group-level maps of the LANG (cyan), AMN (purple), SCAN (maroon), face (orange) and larynx (green) networks. **c,** Enlarged views of the boxed regions in b, showing the arrangement of network patches in the superior, middle and inferior frontal gyri (SFG, MFG and IFG) and the adjacent dorsal, middle and ventral portions of the precentral gyrus (dPrCG, mPrCG and vPrCG), respectively. **d,** Marmoset left-hemisphere cortical parcellation from the Paxinos atlas^108^, shown on a flat map and an inflated surface (inset). Areal colors were assigned from the human parcellation in a for visual reference only and do not imply one-to-one areal homology. **e,** Cortical inputs to four marmoset injection sites, mapped using retrograde tracing data from the Marmoset Brain Connectivity Atlas^55^. Open circles mark the injection sites. Colored dots mark neurons labeled after injection into A45 (CJ800-CTBgr, cyan), A6Va (CJ110-FR, purple), A3a (CJ78-DY, maroon) or A3b (CJ114-FE, orange). **f,** Enlarged views of the three boxed regions in e. The region labels indicate approximate positions relative to the human regions in c for visual comparison across species and do not imply homologous gyri. **g,** Individual retrograde tracing maps for the four injection sites, shown separately in the same order as in e. In the A45 map, labels mark the injection site and the temporal cortical areas PGa/IPa, FST and TE3, which contain neurons projecting to A45. Maps from the replication cases are shown in Supplementary Fig. 17.

## Methods

### 1. Study cohorts and datasets

The precision causal spatiotemporal mapping (C-STiM) framework integrated six multimodal datasets: 1) the densely sampled PBFS healthy-participant cohort (*n* = 12; 5-h rsfMRI and up to 3.49-h task fMRI per participant); 2) the ECoG auditory-naming dataset (*n* = 118 participants; 3,802 recording electrodes in total); 3) the intracranial direct electrical stimulation (DES) cohort (*n* = 13 participants, 60 stimulation sites, 1,205 trials, 30–60 min of pre-operative rsfMRI per participant); 4) Lesion dataset (28 cases) of apraxia of speech (AOS); 5) FDG-PET data of progressive Rolandic apraxia; 6) Tract-tracing data of the marmoset.

#### 1.1 Personalized Brain Functional Sector for speech (pBFS-speech) cohort

##### Participants

Precision fMRI data were collected from 12 healthy, right-handed adult participants (age: 24.9 ± 3.8 [age ± s.d.] years; 5 female). The experimental protocol was approved by the Institutional Review Board of Changping Laboratory (ER-25001-01, 17 April 2025). Written informed consent was obtained from all participants.

##### Resting-state fMRI protocol

All 12 participants completed rsfMRI scanning. During resting-state runs, participants were instructed to remain awake with their eyes open throughout the scan. Each participant underwent ten scanning sessions, with five runs (6 min per run) acquired per session. This yielded a total of 300 min (5 h) of rsfMRI per participant.

##### Speech production localizer task

A 2 × 2 speech-production localizer task was implemented for all 12 participants (Extended Data Fig. 2a). The task crossed stimulus type (sentence versus non-words) with reading mode (overt versus covert), yielding four conditions: overt sentence reading, overt non-words reading, covert sentence reading, and covert non-words reading. Overt reading required participants to read the visually presented stimuli aloud, whereas covert reading required them to read the stimuli silently without vocalization or overt articulatory movements. Each sentence consisted of 10 pinyin syllables (e.g., “xuě huā xiàng màn tiān fēi wŭ de hú dié” [meaning: snowflakes are like butterflies dancing in the sky]). Non-words were generated by recombining initials, finals, and tones to produce pronounceable sequences that followed pinyin orthographic rules but lacked corresponding lexical meanings and syntactic structure (e.g., “fāi kér cùng síao cǎu zūng zièn hǒr jió qē” [no lexical meaning]). Sentence and non-words stimuli were matched for letter count and tone distribution. The sentence–non-words contrast was designed to identify networks associated with higher-order linguistic processing, including semantic, syntactic, and sentence-level pragmatic processing, while the overt-covert reading contrast identified networks preferentially engaged during speech production.

Each run consisted of eight task blocks in pseudo-randomized order. Each block began with a 2-s visual cue indicating the required reading mode, followed by a 1-s blank interval. During the task period, two sentences were presented sequentially, one pinyin syllable at a time at the center of the screen, with each syllable displayed for 0.95 s. A 2-s fixation interval separated the two sentences within a block. Each task block was followed by a 15-s fixation baseline. All 12 participants completed three scanning sessions, each consisting of three runs, yielding nine runs (48.6 min) per participant.

##### Simple and complex syllable-sequence fMRI tasks

A syllable-sequence task was implemented using a block design (Extended Data Fig. 6a). The task contrasted two stimulus types, i.e., simple and complex syllable sequences. Simple sequences consisted of three trisyllabic items, each consisting of repetitions of a single syllable (e.g., /gagaga-tatata-bababa/), whereas complex sequences consisted of alternating syllables (e.g., /tagaba-gataba-bataga/). Participants were instructed to read each visually presented syllable sequence aloud. Each run consisted of 12 task blocks, with six simple blocks and six complex blocks. Block order alternated across runs. Each block contained three syllable sequences randomly sampled from the corresponding stimulus pool. During the task period, each sequence was presented visually at the center of the screen for 5 s, yielding a 15-s task period per block. Each task block was paired with a 15-s fixation baseline. Of the 12 participants, PBFS01 (20 runs, 122 min in total) and PBFS03 (16 runs, 97.6 min in total) completed this syllable sequence task.

##### Speech-component fMRI task

A block-design task was implemented to dissociate component processes involved in speech motor execution (Supplementary Fig. 10a). The task included four conditions: speech, respiration, non-speech orofacial movement, and non-speech phonation. Each run consisted of eight task blocks, with two blocks per condition. Block order was pseudo-randomized within each run and session, such that each set of four consecutive blocks contained one block from each condition. Each block comprised 12 cues. In the speech condition, participants read a 12-pinyin-syllable sentence aloud, one syllable per cue. In the respiration condition, participants followed visual breathing cues indicating inhalation and exhalation phases. In the orofacial movement condition, participants performed non-speech tongue movements (up, down, left, and right) in response to directional arrow cues. In the phonation condition, participants produced non-linguistic humming using laryngeal phonation, without articulatory movements for speech, following tonal cues (/ēn/, /én/, /ěn/, /èn/). Each task block began with a 1.5-s inhalation cue, followed by a 15-s task period containing 12 cues (0.9 s each, separated by 0.1-s blank intervals) and additional 1.5-s inhalation cues after the fourth and eighth cues. Consecutive task blocks were separated by a 13.5-s fixation baseline. All 12 participants completed three sessions of three runs, yielding nine runs (38.7 min) per participant.

##### MRI and respiratory signal acquisition

MRI data were acquired using a 3T GE SIGNA UHP scanner equipped with a 48-channel head coil at Changping Laboratory, China. A high-resolution T1-weighted anatomical image was acquired using a three-dimensional sagittal MPRAGE sequence (TE = 3.5 ms, TR = 2,708 ms, TI = 900 ms, flip angle = 8°, 192 sagittal slices, FOV = 256×256 mm^2^, 1.0×1.0×1.0 mm^3^ voxels). Resting-state and task-based fMRI data were acquired using a gradient-echo echo-planar imaging (EPI) BOLD sequence (TE = 30 ms, TR = 3,000 ms, flip angle = 90°, FOV = 240×240 mm, 47 slices, 3.0×3.0×3.0 mm^3^ voxels).

Respiratory signals were simultaneously recorded during the speech-component task using an MRI-compatible respiratory bellows system (Adult Bellows Assembly for MRI Respiratory/Cardiac Gating, item E8811ED; GE HealthCare). A non-magnetic bellows belt was placed around the participant’s abdomen before scanning and connected to the scanner’s physiological monitoring system to record respiratory signals throughout the task.

#### 1.2 ECoG auditory-naming dataset

##### Participants

The ECoG auditory naming dataset comprised 119 patients with drug-resistant focal epilepsy^46,47^. One patient was excluded due to poor data quality, yielding a final sample of 118 patients (age: 14.88 ± 7.38 years; 58 female), all of whom underwent epilepsy surgery at Children’s Hospital of Michigan or Harper University Hospital in Detroit. Data collection was approved by the Wayne State University Institutional Review Board (048404 MP2E), with informed consent obtained from patients or guardians and assent from children aged 13 years or older. All patients received intracranial implantation of platinum subdural grid and strip electrodes (10-mm center-to-center spacing; PMT Corporation, Chanhassen, MN, USA) to identify the epileptogenic zone and eloquent cortex. Pre-operative structural MRI and post-implantation CT scans were acquired for anatomical reconstruction and electrode localization.

##### Auditory naming task

Following electrode implantation, video-iEEG monitoring was performed using the Nihon Kohden system (Nihon Kohden America, Foothill Ranch, CA, USA), with signals digitized at 1,000 Hz. During the task, patients were awake and seated comfortably on a bed in a quiet room, and none had experienced a seizure within 2 h prior to testing. Auditory questions (beginning with ‘what’, ‘where’, ‘when’ or ‘who’) were presented via a speaker, eliciting overt one- or two-word noun answers (e.g., ‘bird’ or ‘plane’ for ‘what flies in the sky?’). Up to 100 trials were delivered per patient, with question durations ranging from 1.2 to 2.4 s (median: 1.8 s). Stimulus and response onsets were identified using a photosensor and a microphone. Invalid or unanswered trials were discarded before analysis.

#### 1.3 Intracranial direct electrical stimulation cohort

##### Participants

Thirteen right-handed patients with drug-resistant focal epilepsy (age= 29.54 ± 9.56 years; 6 female) were recruited from the First Affiliated Hospital of Fujian Medical University, Fuzhou, China (demographic details in Supplementary Table 4). All were native Mandarin speakers with normal speech-motor function. Each patient underwent pre-operative MRI acquisition followed by stereo-electroencephalography (sEEG) implantation. Electrode placement was determined solely by clinical indications and independent of this study. Participant-specific seizure-onset zones, determined by the clinical epilepsy team, are provided in Supplementary Table 5. Written informed consent was obtained from all participants or their legal guardians. The study was approved by the Medical Ethics Committee of the First Affiliated Hospital of Fujian Medical University ([2024]743).

##### MRI and CT acquisition

Pre-operative structural MRI data were acquired from 13 participants: 12 were scanned on 3T Siemens MAGNETOM Prisma scanners, and one was scanned on a 7T Siemens MAGNETOM Terra scanner (Siemens Healthineers, Erlangen, Germany). All 3T scans used a three-dimensional sagittal MPRAGE sequence (TR = 2,000 ms, TE = 2.26 ms, TI = 900 ms, flip angle = 8°, matrix = 256 × 232, nominal isotropic voxel size = 1.0 mm) with a 20-channel or 64-channel head/neck coil. The 7T scan used a three-dimensional sagittal MP2RAGE/FLAWS sequence (TR = 5,000 ms, TE = 1.54 ms, TI = 1,700 ms, flip angle = 5°, matrix = 290 × 272, nominal isotropic voxel size = 0.75 mm, parallel-imaging acceleration factor = 3) with an 8-transmit/32-receive-channel head coil. In addition, post-implantation CT scan was performed and coregistered with structural MRI to localize electrode contacts.

RsfMRI data were acquired on 3T Siemens MAGNETOM Prisma scanners, equipped with a 20-channel or 64-channel head/neck coil. Functional images were acquired using a two-dimensional simultaneous-multislice gradient-echo echo-planar imaging sequence (TE = 30 ms, TR = 3,000 ms, flip angle = 90°, FOV = 240 × 240 mm^2^, 50 slices, 3.0 × 3.0 × 3.0 mm^3^ voxels). Each run lasted 6 min. Each participant completed 5–10 runs, yielding 30–60 min of rsfMRI data. Participants were instructed to remain awake and keep their eyes open throughout the scan without engaging in any specific task.

##### Direct electrical stimulation and multimodal recording

DES was delivered using a Neuracle HEEG NSH0256 system (Neuracle, China) in bipolar mode via sEEG platinum-iridium contacts (contact diameter: 2 mm; inter-contact length: 1.5 mm; Rishena Medical, China). For each participant, stimulation parameters (frequency, pulse width, duration and current amplitude) were informed by routine clinical cortical stimulation mapping. For face- and larynx-network DES experiments, current amplitude was increased until muscle responses were elicited. For other DES experiments, current amplitude and duration were titrated to the maximum level that did not evoke passive motor effects (e.g., lip twitching), with current amplitude capped at the clinically determined limit. Sites at which stimulation elicited after-discharges were excluded. Detailed stimulation parameters are provided in Supplementary Table 6.

Audio, respiratory and EMG signals were recorded during DES using a multimodal acquisition system synchronized to stimulation onset via trigger pulses. Audio signals were recorded using a microphone at 8 kHz, respiratory signals were acquired using an abdominal respiratory belt (HKH-11C respiratory sensor, HUAKE, China) at 50 Hz, and EMG signals were recorded using a wireless acquisition device (NeuroHUB, Neuracle, China) at 1,000 Hz.

##### Behavioral tasks and physiological recordings during DES

DES was delivered at network-defined sites during four experiments: picture naming, syllable-sequence production, respiratory recordings at rest, and face/larynx EMG recordings at rest. Experimental procedures and participant instructions are provided in Supplementary Table 7. The numbers of stimulation sites and trials for each task and network are summarized in Supplementary Table 8.

The picture-naming task followed the established DES language-mapping paradigm^17^. Participants named objects presented on a screen as quickly and accurately as possible (e.g., naming an apple as ’this is an apple’). On each trial, DES began before picture stimulus onset. Stimulation sites were selected within each participant’s LANG network, delineated using precision functional mapping of rsfMRI data.

During the syllable-sequence DES task, adapted from a previously described paradigm^2^, participants read aloud visually presented non-words syllable sequences. In the simple condition, sequences consisted of identical syllables repeated three times (e.g., /bababa-tatata-gagaga/), whereas the complex condition comprised three different syllables (e.g., /bataga-tabaga-gataba/). Stimulation sites were selected within the individualized AMN, with nearby sites outside its boundaries serving as controls. Syllable and inter-syllable durations as well as speech error rates were extracted from audio recordings.

During respiratory recordings, participants lay quietly on a bed with their mouths closed and breathed normally. Stimulation was delivered at individualized SCAN sites and nearby control sites outside the SCAN boundaries. Respiratory amplitude and rate were derived from the belt recordings and compared between the stimulation period and the pre-stimulation baseline (no stimulation).

During face/larynx EMG recordings, participants lay quietly on a bed while EMG activity was simultaneously recorded from the jaw (or oral commissure) and laryngeal muscles. Stimulation was delivered at sites within the individualized face and larynx networks.

#### 1.4 AOS lesion dataset

The AOS lesion dataset was assembled through systematic literature searches of published case reports, case series, and observational studies documenting brain lesions. Keyword searches were performed in PubMed. The search strategy combined MeSH terms and free-text keywords, including “Apraxia”, “apraxia of speech”, “speech apraxia”, and “verbal apraxia”. Studies were eligible if they fulfilled the following predefined inclusion criteria: (i) publications in English or Japanese; (ii) patients’ information was reported; (iii) confirmed diagnosis of AOS; (iv) CNS lesion etiology; and (v) published images of sufficient quality and completeness for mapping. In total, 28 AOS lesion cases were included. Lesion masks were manually reconstructed from source images (Y.L.) and independently verified by a board-certified neuroradiologist (M.Z.). All lesions were mapped into the standard MNI152 space.

#### 1.5 The progressive Rolandic apraxia FDG-PET case

A previously reported 51-year-old right-handed woman experienced dyspnea during speaking and eating, accompanied by spastic dysarthria and a three-year history of progressive left-arm rigidity and apraxia^50^. She was diagnosed with probable corticobasal syndrome and described as a case of progressive Rolandic apraxia. We reconstructed her reported cortical hypometabolic regions from published ^18^F-fluorodeoxyglucose positron-emission tomography/computed tomography (FDG-PET/CT) findings. Four reported MNI coordinates marked hypometabolic maxima in the dorsal, middle and ventral right motor cortex and the right supplementary motor area. A 10-mm spherical region of interest was generated around each coordinate in the ICBMAsym template volume, with additional regions delineated manually from the published PET image. The resulting masks were projected onto the right-hemisphere ICBMAsym cortical surface for comparison with the SCAN.

#### 1.6 Marmoset comparative dataset

Retrograde tracer data from the common marmoset (*Callithrix jacchus*) were obtained from the publicly available Marmoset Brain Connectivity Atlas (https://www.marmosetbrain.org/). Injection cases were selected: CJ800-CTBgr (A45), CJ110-FR (A6Va), CJ78-DY (A3a), CJ114-FE (A3b), CJ182-CTBgr (V4(VLA)), CJ215-CTBgr (A45), W6DR-FE (V5(MT)). Anatomically annotated injection sites and distributions of retrogradely labeled neurons were visualized on the cortical flat map of the Nencki–Monash template^55^ with Paxinos’s cytoarchitectonic boundaries overlaid^108^. For anatomical reference, the 116 cortical areas of the left-hemisphere atlas were manually assigned colors from the Human Connectome Project (HCP) multimodal parcellation^24^. Areas were primarily assigned approximate color references according to anatomical information. When multiple human parcels served as references, their RGB values were averaged with equal weights. This color scheme was used solely for visualization and did not imply one-to-one cross-species areal homology.

### 2. MRI processing

MRI data preprocessing, including anatomical and functional MRI, was performed by DeepPrep v25.1.0^109^. Specifically, anatomical data preprocessing was performed using FreeSurfer (v7.2.0) for data conformation, with N4 bias field correction (SimpleITK v2.3.0)^110^ applied to the T1-weighted images as a reference for the entire pipeline. Brain tissue segmentation, including cerebrospinal fluid, white matter, and gray matter, was conducted using FastSurferCNN (v1.1.0)^111^, cortical surface reconstruction was performed with FastCSR (v1.0.0)^112^, and surface alignment to the FreeSurfer standard template (fsaverage) was achieved using SUGAR (v1.0.0)^113^. Functional preprocessing included motion correction (mcflirt, FSL v6.0.5.1)^114^ and slice-timing correction (3dTshift, AFNI v24.0.00)^115^. The first two volumes as dummy scans of each run were removed. The BOLD reference image was aligned to the T1w reference using boundary-based registration^116^ and resampled to the fsaverage6 surface template.

For rsfMRI post-processing, timeseries were linearly detrended and bandpass filtered (0.01–0.08 Hz). Denoising was then performed using bCompCor^34^ and nuisance regression, including six motion parameters, white-matter, ventricular, and global signals, together with their first temporal derivatives. For the long-duration rsfMRI data from the PBFS healthy-participant cohort, no spatial smoothing was applied to the residual surface timeseries. For rsfMRI data from the DES cohort, the residual surface timeseries were smoothed using a 2.55-mm Gaussian kernel. The left- and right-hemisphere surface timeseries were then recombined into CIFTI dense timeseries for subsequent analyses. Resting-state runs were excluded if the mean framewise displacement exceeded 0.3 mm.

Task fMRI post-processing was performed on the fsaverage6 surface timeseries generated by DeepPrep. For each task run, left- and right-hemisphere surface timeseries were smoothed with a 1.70-mm Gaussian kernel. After spatial smoothing, the remaining timeseries were high-pass filtered using a 128-s cutoff. Runs were excluded using the same criteria as rsfMRI data.

### 3. fMRI analyses

#### 3.1 Precision functional network mapping

We first constructed a group-level atlas by modifying Gordon’s canonical network atlas^31^. Three modifications were made: adding the somato-cognitive action network (SCAN) delineated by Gordon et al.^41^ and Ren et al.^90^, subdividing the larynx network from the canonical face somatomotor network, and updating the action-mode network^42^ (AMN). The laryngeal subdivision was identified by applying k-means clustering within the face network to rsfMRI data from 30 participants, each contributing 5-h rsfMRI data. Following Badke D’Andrea et al.^117^, we redefined the AMN as a single network encompassing the anterior, central, and lateral AMN subnetworks, associated with decision, action, and feedback processing. The Pars Marginalis subnetwork was excluded because its functional annotation remains uncertain, with a tentative association with bodily-self representation. Overall, 17 large-scale and sensorimotor networks were included in the speech-production localizer analyses (Supplementary Fig. 2)^41^.

Using this group-level atlas as a reference, we delineated individual cortical networks following our personalized functional network mapping approach in an iterative manner^33,34,90^. Briefly, each cortical vertex was assigned to the network whose average timeseries showed the strongest correlation with its BOLD signal. Assignments were then iteratively refined to obtain participant-specific network labels and boundaries, which were used to define regions for functional analyses and classify stimulation sites by network membership.

#### 3.2 Seed-based functional connectivity analysis

Seed-based RSFC was estimated on the cortical surface using two types of seeds. For stimulation-site analyses, sEEG electrode locations identified on post-implantation CT were mapped to the cortical surface, and the corresponding vertices were used as seeds. For frontal-pathway analyses, nine seeds were selected in a representative PBFS participant, with one seed in each LANG, AMN and SCAN region along the superior, middle and inferior frontal pathways (Extended Data Fig. 10). For each participant, all rsfMRI runs were concatenated, and each seed timeseries was correlated with the timeseries of every cortical vertex across both hemispheres using Pearson’s correlation. Correlation coefficients were Fisher’s *z*-transformed to generate whole-cortex RSFC maps. For visualization of stimulation-site connectivity, RSFC maps were projected onto each participant’s native cortical surface and smoothed with a 1.27-mm Gaussian kernel. Frontal-pathway maps were displayed without additional smoothing.

#### 3.3 Task-fMRI activation analyses

Task activations were analyzed using a three-level general linear model (GLM) framework implemented in FSL FEAT/FILM^118^. At the first level, condition-specific event waveforms were convolved with the double-gamma hemodynamic response function to generate task regressors, with six rigid-body motion parameters included as nuisance regressors. These models yielded run-level contrast estimates and their variance maps. At the second level, contrast estimates were combined across runs within each participant using fixed-effects modeling, testing each contrast across runs against a null hypothesis of zero activation. At the third level, participant-level contrast maps were entered into a one-sample group model using mixed-effects inference. GLM contrast estimates (β values) were used for subsequent statistical analyses, whereas the corresponding higher-level *Z*-statistic maps were used for visualization. Individual whole-cortex maps were displayed using participant- and contrast-specific network-area-matched thresholds. Participant- and contrast-specific Z-statistic display thresholds are provided in Supplementary Table 1.

For the speech-production localizer task, vertex-wise participant-level *β* values were averaged within each individualized left-hemisphere network to obtain network-level activation estimates. Three participant-level activation differences (overt sentence > covert non-words, sentence > non-words, overt > covert) were tested within each network across the pBFS-speech cohort. For the sentence–non-words contrast, we averaged overt and covert activation before calculating the difference. For the overt–covert contrast, activation was averaged across sentence and non-words reading.

For the simple and complex syllable-sequence task, PBFS01 and PBFS03 were analyzed using run-level condition estimates, separately. Within each run, vertex-wise *β* estimates were averaged within the individualized left-hemisphere AMN, LANG, SCAN, face and larynx networks. Paired run-level estimates were compared within each participant.

For the speech-component fMRI task, three contrasts characterized respiratory, phonatory and orofacial motor activity: respiration versus fixation baseline, non-speech phonation versus respiration, and non-speech orofacial movement versus respiration. To visualize relative network-level activation, mean positive *Z*-statistics within the individualized left-hemisphere SCAN, larynx and face networks were normalized to sum to one for each participant and contrast, then averaged across the pBFS-speech cohort and displayed in a radar plot (Fig. 4b). To evaluate whether combining the three components could represent the speech motor activation pattern, we quantified the spatial similarity between the summed map and the observed speech map within the sensorimotor cortex (Fig. 4c). The summed speech motor execution map was an equally weighted contrast of the non-speech phonation, non-speech orofacial movement and respiration conditions, and the observed speech map was the speech > fixation contrast. Respiratory belt signals were z-scored within each run and averaged across time-aligned blocks within each participant and condition to yield mean respiratory curves (Supplementary Fig. 10b).

#### 3.4 Spatial ordering of the LANG–AMN–SCAN pathways

We tested whether individualized left-hemisphere parcels of the LANG, AMN and SCAN followed a consistent anterior-to-posterior order along the superior, middle and inferior frontal pathways across the pBFS-speech cohort. Each parcel’s position was defined as the median y coordinate (anterior–posterior axis) of its constituent vertices in each individual. Each pathway was analyzed separately, including only participants with all three patches present. To calculate each patch’s spatial distribution along the anterior–posterior axis (Fig. 5), we divided the y axis into 5-mm bins and calculated the percentage of the patch’s total surface area within each bin for each participant. Group profiles show the mean proportion in each bin across participants with that patch present, with pointwise 95% confidence intervals estimated from 10,000 participant-level bootstrap resamples. To assess whether the LANG, AMN and SCAN patches differed in their typical anterior–posterior positions, we tested for pairwise differences in median position across participants. Within each frontal pathway, we pooled the anterior–posterior position estimates for each pair of networks, randomly reassigned network labels 5,000 times while preserving each network’s sample size, and calculated a two-sided *P* value as the proportion of permutations in which the absolute difference in median position was at least as large as the observed absolute difference.

### 4. ECoG signal analysis

#### 4.1 Electrode localization and signal preprocessing

Post-implantation CT was co-registered with pre-operative T1w MRI to localize recording contacts, and their coordinates were mapped to the fsaverage6 cortical surface. Signals were referenced to a bipolar montage, with each channel localized to the geometric midpoint between its two constituent contacts. Bipolar pairs were excluded if the inter-contact distance exceeded 15 mm or the midpoint was more than 3 mm from the cortical surface mesh. The remaining signals were notch filtered at 60 Hz and its harmonics. Bipolar channels were then excluded following visual inspection for excessive line noise, recording artifacts, interictal epileptiform activity or involvement in the seizure-onset zone. Analyses focused on the left hemisphere, given the established left lateralization of language functions^36,119,120^, with 3,802 bipolar channels (referred to as electrodes) retained after quality control. Trials were epoched from −1 to 3 s relative to auditory-stimulus offset or −3 to 3 s relative to response onset. Baseline was defined as −800 to −200 ms relative to auditory-stimulus onset.

#### 4.2 Identification of speech-responsive electrodes

Preprocessed electrode signals were bandpass filtered at 70–110 Hz. The high-gamma activity (HGA) amplitude envelope was extracted using the Hilbert transform, smoothed with a Savitzky–Golay filter (151-ms window), and expressed as the percentage change from baseline. Electrodes were classified as task-responsive if HGA increased by >10% relative to baseline in any of four windows relative to auditory-stimulus offset: [−1000, −500] ms, [−500, 0] ms, [0, 500] ms and [500, 1000] ms^69,121,122^. The face and larynx networks were combined into a face/larynx network, due to their anatomical proximity, shared involvement in speech-motor execution, and limited electrode counts in the larynx network. Responsive electrodes were mapped to the LANG (*n* = 196), AMN (*n* = 128), SCAN (*n* = 43) and face/larynx network (*n* = 196, compromising 169 and 27 electrodes for face and larynx networks, respectively). To examine regional heterogeneity within networks, each functional network was further subdivided into patches based on anatomical organization and electrode coverage. Only patches represented by at least 5 responsive electrodes from five participants were included (Extended Data Fig. 5): LANG (superior, middle and inferior) , AMN (superior, middle, inferior, the dorsolateral prefrontal cortex (DLPFC) and supramarginal gyrus (SMG)), and SCAN (middle and inferior). The numbers of electrodes and participants included in each network or patch are summarized in Supplementary Table 2.

#### 4.3 Estimation of temporal responses

For each electrode, responses were averaged across trials and downsampled to 20 Hz by averaging within consecutive, non-overlapping 50-ms windows. This resolution reduced fine-scale fluctuations while retaining regional differences in response timing. Network and patches response profiles were estimated using hierarchical bootstrapping^123–125^. Specifically, at each bootstrap iteration, participants were sampled with replacement, followed by resampling of electrodes within each selected participant. The resampled electrode timeseries were averaged to obtain a group-level response profile for each network or patch. Onset latency was defined as the first time point at which HGA remained more than 10% above baseline for at least 300 ms. This procedure was repeated 5,000 times to estimate the median onset latency and its 95% confidence interval.

Timing differences between functional networks were assessed using non-parametric permutation tests on the bootstrap-derived onset latency distributions^126,127^. Specifically, for each network pair, the observed statistic was the difference in median onset latency between network B and network A, with positive values indicating earlier activation of network A. The two latency distributions were pooled and randomly reassigned between network labels while preserving sample sizes. The median latency difference was recalculated for each of 5,000 permutations to generate a null distribution. Two-sided *P* values were calculated as the proportion of permuted differences whose absolute values equaled or exceeded that of the observed difference.

We compared absolute differences in HGA onset latency between functional patches belonging to different networks within the same anatomical region (within-region) and between patches belonging to the same network across different anatomical regions (within-network) using 5,000 bootstrap iterations. Only patches containing at least 5 responsive electrodes from five participants were used for analysis and the superior SCAN patch was thus excluded in the analysis^48^. The superior region therefore comprised LANG and AMN patches, whereas the middle and inferior regions each comprised LANG, AMN and SCAN patches. In each bootstrap iteration, electrodes within each patch were resampled with replacement, preserving the original number of electrodes. The resampled HGA time courses were averaged, and patch onset latency was defined as the first time point at which the mean HGA remained more than 10% above baseline for at least 300 ms. For the within-region comparison, absolute onset latency differences were averaged across all pairs of patches within each anatomical region and subsequently across the three regions with equal weighting. For the within-network comparison, absolute onset latency differences were averaged across all pairs of patches within each functional network and subsequently across the three networks with equal weighting. The median difference between the resulting bootstrap distributions was assessed using the non-parametric permutation test described above.

#### 4.4 Granger causality analysis

Directed interactions between functional networks were assessed using frequency-domain time-reversed Granger causality (GC)^128–130^. Analyses included 42 participants with electrode coverage in at least two target networks. Preprocessed signals were baseline-corrected, linearly detrended and downsampled to 300 Hz, and stationarity was assessed using the Kwiatkowski–Phillips–Schmidt–Shin test. GC was estimated between HGA-responsive electrodes from −500 to 500 ms relative to auditory-stimulus offset. For each electrode pair, a multivariate autoregressive model (order = 10) was fitted using BSMART^131^ to obtain bidirectional GC spectra over 0–150 Hz. GC values in the high-gamma band (70–110 Hz) were extracted to characterize directed interactions between networks. To reduce spurious coupling, GC was recomputed after reversing the temporal order of both timeseries. For each directed network pair, the corrected GC score was calculated by subtracting the time-reversed estimate from the original estimate. Positive scores indicated that GC from network A to network B exceeded its time-reversed counterpart. For each directed network pair, differences were averaged across electrode pairs within each participant. Participant-level means were tested against zero using two-sided one-sample t-tests, with FDR correction for multiple comparisons.

### 5. Direct electrical stimulation analysis

#### 5.1 Electrode localization

Each participant’s post-implantation CT was co-registered with the pre-operative T1w MRI using an affine transformation for electrode localization. DES site locations were recorded by the surgical planning system of the Remebot® neurosurgical robot (Beijing Baihui Weikang Technology Co., Ltd., Beijing, China). Coordinates were transformed from native T1 space onto fsaverage6 surface space using FreeSurfer.

#### 5.2 Network topography-based projection of individualized stimulation sites

Anatomical projection onto a group-level template may place individualized DES sites outside the corresponding group-level network because functional network topography varies across individuals. We therefore used network topography–based projection to preserve each site’s relative position within its individualized functional network when mapping it to the corresponding group-level network for visualization (Fig. 3c, Fig. 4d, Extended Data Fig. 7a). Stimulation sites and functional networks were represented on the fsaverage6 surface, with right-hemisphere data mapped to a symmetric left-hemisphere representation. Within each individualized functional patch and its group-level counterpart, 19 anchor vertices were identified to characterize geometry and orientation: the centroid, six extrema along the anterior–posterior, dorsal–ventral and medial–lateral axes, and 12 extrema defined by pairwise combinations of these axes. Surface geodesic distances from each site to these anchors were normalized by a region-specific scale, defined as the 95th percentile of centroid-to-vertex distances. Each site was then mapped to the group-level vertex whose normalized distance profile best matched its own, as determined by the minimum root-mean-square difference. Control sites were mapped using the same procedure, with the nearest individualized functional patch as the reference.

#### 5.3 Behavioral and physiological analyses

Behavioral and physiological analyses assessed the immediate effects of DES on picture naming, speech timing, respiration, and laryngeal and orofacial EMG activity. Recordings were aligned with stimulation onset and offset using task and DES event markers. Trials were manually inspected and excluded if recordings were incomplete, stimulation timing could not be reliably determined, or signal quality prevented reliable annotation or feature extraction.

##### Picture-naming task analysis

Audio recordings were manually reviewed by blinded raters to identify naming errors, defined as failure to retrieve the picture name after initiating ‘This is …’ or production of an incorrect name. For each participant, response counts were summarized in a 2 × 2 contingency table by stimulation condition and response accuracy. Stimulation and no-stimulation conditions were compared using two-sided Fisher’s exact tests, with odds ratios reported as effect-size estimates. Pronunciation quality of the carrier phrase ‘This is …’ was assessed by six blinded raters and compared between stimulation and no-stimulation trials.

##### Syllable-sequencing task analysis

To assess speech-sequencing performance, syllable-sequence recordings were segmented into trials, and the onset and offset of each of the nine syllables were manually annotated by blinded raters. Syllable duration was defined as the interval between its onset and offset; inter-syllable duration was defined as the interval between consecutive syllables. Speech errors were classified as distortion, defined as phonetically distorted phoneme insertions, substitutions or deletions; stuttering, defined as disfluencies involving phonemes or syllables, including false starts, halting and articulatory groping; or pause, defined as an interruption between trisyllabic items rather than between syllables within an item. Gaps between the three trisyllabic items were excluded, leaving six within-item inter-syllable intervals per correctly annotated trial. Intervals overlapping the stimulation period were classified as stimulation-exposed. Syllable and inter-syllable durations were analyzed separately in nine participants, seven of whom also had control-site data. Each model included condition as a fixed effect, with no-stimulation as the reference and random intercepts for participant, site within participant, and trial within site. For simple sequences, analogous models were fitted in six participants, with random intercepts for participant and trial.

##### Respiratory signal analysis

Respiratory signals were temporally aligned with the stimulation events. Each stimulation trial was extracted together with a no-stimulation baseline lasting 1.5 times the stimulation duration, and the combined baseline and stimulation data were min–max normalized to 0–1. Respiratory amplitude was calculated as the mean absolute difference between temporally ordered peak–trough pairs. Respiratory rate was estimated from intervals between consecutive peaks and troughs and expressed in breaths per minute. Linear mixed-effects (LME) models included site type, stimulation period, and their interaction as fixed effects, with random intercepts for participant, site within participant, and respiratory trial within site.

##### Electromyographic signal analysis

EMG signals were temporally aligned with DES events using shared triggers. Each analysis window was centered on a stimulation pulse and extended to the midpoints between that pulse and the preceding and following pulses, yielding non-overlapping windows matched to the stimulation frequency. Response magnitude was quantified as the peak-to-trough amplitude within each window. For each participant and stimulation site, pulse-wise amplitudes from paired orofacial and laryngeal EMG channels were compared using two-sided paired-sample t-tests.

### 6. Robust lesion network mapping of AOS

rLNM introduced in our previous study^43^, was used to identify functional networks associated with AOS while controlling for connectome-driven bias using null-model permutation testing. Briefly, RSFC maps were generated for each lesion using a 1000-participant normative rsfMRI connectome derived from Genomics Superstruct Project (GSP) dataset^132^ and combined to quantify convergence across AOS lesions. An anatomy-preserving spatial null model was constructed by randomly repositioning lesions while preserving their size, shape and inter-lesion overlap distribution. Repeating this procedure 10,000 times generated a voxel-wise null distribution of lesion-network convergence. Observed convergence was compared with this distribution to obtain empirical *P* values. Voxels surviving correction with *P*_FDR_ < 0.005 defined the rLNM sensitivity map for AOS.

### 7. Statistical testing

We used Wilcoxon signed-rank tests to assess network activation during task fMRI and pronunciation quality in the picture-naming task during DES. We used Pearson’s correlation to quantify the spatial similarity between pairs of brain maps. Statistical significance was assessed using spin tests for whole-brain cortex, and BrainSMASH^133^ for sensorimotor cortex. We used nested LME models to assess the group-level DES effects at AMN and SCAN sites versus their corresponding control sites. Model contrasts were tested using two-sided t-tests with Satterthwaite-approximated degrees of freedom. Other statistical analyses are described in the relevant sections above. *P* values were corrected for multiple comparisons using FDR correction where necessary.

## Data availability

The auditory-naming ECoG dataset is publicly available from OpenNeuro, https://openneuro.org/datasets/ds006234/versions/1.0.0. Marmoset tract-tracing data were obtained from the Marmoset Brain Connectivity Atlas, https://www.marmosetbrain.org/. Task stimuli are publicly available on GitHub at https://github.com/pBFSLab/Speech. The normative functional connectome derived from 1,000 participants of the GSP for rLNM analysis is available at https://github.com/pBFSLab/rLNM. Participant-specific functional parcellations and task activation maps from the pBFS-speech cohort, together with the AOS rLNM map generated in this study, are also publicly available at https://github.com/pBFSLab/Speech.

## Code availability

All task fMRI and DES stimuli were presented using Psychtoolbox-3, https://www.psychtoolbox.net/. All fMRI data were preprocessed using DeepPrep, https://deepprep.readthedocs.io/; all electrophysiological data were processed using FieldTrip, https://www.fieldtriptoolbox.org/. Custom analysis code is available at https://github.com/pBFSLab/Speech and https://github.com/pBFSLab/rLNM. Software packages included Python v.3.9, https://www.python.org/; MATLAB R2020b, https://www.mathworks.com/; Connectome Workbench v.1.5, https://humanconnectome.org/software/connectome-workbench; FreeSurfer v.7.2.0, https://surfer.nmr.mgh.harvard.edu/; FSL v.6.0, https://fsl.fmrib.ox.ac.uk/fsl.

